# MXRA8 Enables Chikungunya Virus Entry through Unconventional Endocytosis

**DOI:** 10.64898/2026.12.18.773198

**Authors:** Charlotte Arpin-André, Ewan MacDonald, Nelly Audemard, Lise Holsteyn, Sébastien Lyonnais, Satish Moparthi, Ismahene Mesbah, Mathilde Decourcelle, Félix Rico, Julien Viaud, Stéphane Vassilopoulos, Stéphane Bodin, Cécile Gauthier, Laurence Briant, Laura Picas

## Abstract

Entry into host cells is a critical step in the life cycle of vector-borne viruses such as the chikungunya virus (CHIKV). CHIKV and several related arthritogenic alphaviruses engage the cell surface receptor MXRA8 for efficient viral entry and infection. However, how CHIKV interacts with MXRA8 at the cell surface and how the resulting complex is internalized into the endocytic compartment remain unclear. Using atomic force microscopy-based approaches, protein-proximity labeling, and advanced imaging, we show that MXRA8 promotes CHIKV adhesion through stiff linkages at the cell surface. This efficient virus-receptor binding couples the complex to an unconventional, flotillin-mediated endocytic mechanism. Correlative light and electron microscopy further show that flotillin-positive membrane invaginations differ structurally from canonical clathrin-coated lattices. Together, our findings identify flotillin-dependent endocytosis as a route of CHIKV entry and establish a role for MXRA8 in directing CHIKV to flotillin-rich endocytic carriers that support productive infection.

## INTRODUCTION

Chikungunya virus (CHIKV) is the most prevalent and widely distributed arthritogenic alphavirus, making it a prototypic model for the family, which also includes Mayaro (MAYV), Ross River (RRV), and O’nyong-nyong (ONNV) viruses(*1*, *2*). These RNA viruses are transmitted by *Aedes* mosquitoes and cause major outbreaks of febrile illness characterized by myalgia and debilitating musculoskeletal symptoms as their vectors’ ranges expand(*3*). Alphavirus entry into host cells is a critical step in the viral life cycle and depends on interactions between the virus and host-cell surface receptors (*4*, *5*). These interactions shape viral tropism, immune activation, and chronic disease, making them important antiviral targets(*1*, *2*). At the cell surface, virus-receptor interactions are dynamic in which receptor engagement and signaling events ultimately facilitate viral internalization (*6*). How exactly these dynamic virus-host cell membrane interactions support the early stages of alphavirus infection remains to be understood.

Alphavirus particles are decorated with 80 envelope spikes, each consisting of trimers of E1– E2 glycoprotein heterodimers. E2 primarily mediates attachment and receptor binding, whereas E1 facilitates fusion with the endosomal membrane in the acidic conditions of the endosomal lumen (*2*). Studies have reported differing mechanisms of CHIKV entry in target cells: several describe a predominantly clathrin-mediated pathway, while micropinocytosis appears to be the uptake route in muscle cells, possibly reflecting cell-type-specific mechanisms of entry (*7–9*). In addition, the prototypical African 37997 and LR-2006 CHIKV strains were shown to hijack Eps-15 to enter embryonic kidney cells (*10*).

Alphaviruses interact with a wide range of host factors on the cell surface (*11*). Amongst these, MXRA8, an immunoglobulin-like receptor, acts as an entry receptor and is required for efficient endocytosis and infection for CHIKV and several arthritogenic alphaviruses (*12–15*). MXRA8 is highly expressed in mesenchymal and musculoskeletal cell types, including fibroblasts, osteoblasts, chondrocytes, and skeletal muscle cells, consistent with the tropism and clinical manifestations of arthritogenic alphaviruses (*1*, *16*, *17*). Cryo-EM studies have shown that CHIKV E1-E2 heterodimers directly interact with multiple MXRA8 contact sites, supporting its role in mediating viral entry (*12*). How MXRA8 traffics from the cell surface into endosomal compartments, and how its interaction with CHIKV shapes the viral entry pathway, remain to be determined.

Here, we developed fluorescent CHIKV pseudoparticles to investigate the dynamics of CHIKV binding and entry into human cells. Using this tool, we applied correlative light–atomic force microscopy (CLAFM) to analyze the nanoscale MXRA8 recruitment at CHIKV binding sites. Dynamic force spectroscopy with CHIKV-functionalized AFM cantilevers showed that MXRA8 enhances CHIKV binding to target cells by promoting highly adhesive local regions through stiff virus-receptor linkages at the surface of MXRA8-expressing cells. We provide evidence that MXRA8 and CHIKV are endocytosed through a flotillin-dependent, clathrin-independent micropinocytic mechanism. Correlative microscopy combining CLAFM with super-resolution fluorescence microscopy and platinum replica electron microscopy (CLEM) further showed that MXRA8 associates with flotillin-positive membrane invaginations that are spatially and structurally distinct from clathrin-coated structures. Together, our results show that CHIKV hijacks flotillins to enter and infect cells, providing insight into the molecular mechanisms underlying the early stages of MXRA8-dependent arthritogenic alphavirus infection.

## RESULTS AND DISCUSSION

### CHIKV binding triggers MXRA8 clustering on the host cell surface

To investigate the early steps of CHIKV entry using imaging techniques, we engineered fluorescent CHIKV pseudoparticles containing the structural proteins (capsid, E1-3, and 6k) from the prototypical 37997 CHIKV strain, fused to the bright fluorophore Ruby3 (C-Env-Ruby3). These particles are hereafter referred to as CHIKV-like particles (CHIKV-LPs) (Fig. 1A). HEK cells transfected with the pCAGs-C-Env-Ruby3 plasmid expressed both E1 and Ruby3, as confirmed by immunofluorescence (Fig. 1B). Western blot analysis detected the Env-Ruby3 fusion protein in cell lysates and culture supernatants (Figure S1), while density-gradient purification showed that it sedimented at a density consistent with incorporation into pseudoparticles (Fig. S1). Further structural characterization of C-Env-Ruby3 particles by transmission electron microscopy (TEM) and correlative light–atomic force microscopy (CLAFM) revealed that the sedimented fraction consisted of fluorescent CHIKV-LPs with a spherical, enveloped morphology and a mean diameter of 77 ± 16 nm (Fig. 1A and Fig. S2). Next, we assessed the biological relevance of the fluorescent pseudoparticles. Quantitative flow cytometry confirmed CHIKV-LP binding and entry in a human epithelial RPE-1 cell model (Fig. S3A). Further confocal microscopy analysis showed that CHIKV-LPs accumulated on susceptible cells, where they colocalized with MXRA8 and previously reported host factors, such as clathrin(*8*), at early time points (i.e., 5 min after CHIKV-LP binding) (Fig. S3B). After 10 min of incubation, CHIKV-LPs accumulated in EEA1-positive endosomes (Fig. S3B), consistent with their functional internalization observed by flow cytometry (Fig. S3A). Taken together, these observations confirm that the engineered CHIKV pseudoparticles faithfully engage the expected host machinery during the early stages of CHIKV infection.

**Figure 1.**
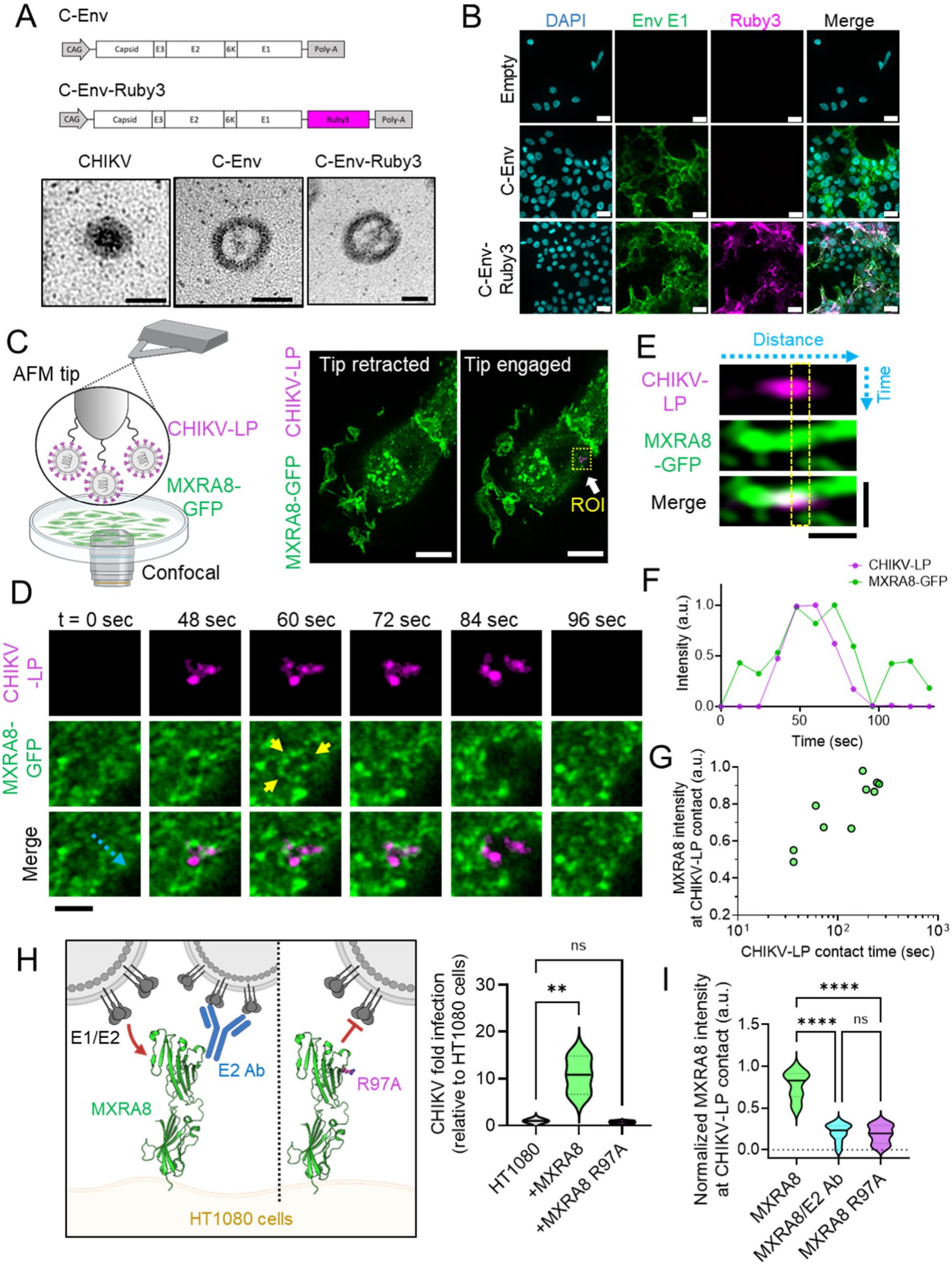
Dynamics of C-Env-Ruby3 pseudoparticles (CHIKV-LPs) and MXRA8 interaction in live cells. A) Schematic representation of the C-Env and C-Env-Ruby3 expression vectors, derived from CHIKV strain 37997, used for pseudoparticle production. TEM images of WT CHIKV (strain 37997), C-Env and C-Env-Ruby3 pseudoparticles. Scale bar, 50 nm. B) Confocal images of HEK 293T cells not transfected (Empty) or transfected with C-Env (middle) or C-Env-Ruby3 (bottom) with the corresponding pCAGs plasmids. Cells were stained with an anti-envelope E1 antibody (Env E1, green) to visualize the expression of the CHIKV envelope in cells. Ruby3 is only expressed in cells transfected with C-Env-Ruby3 (magenta). C) Schematics of the correlative light and AFM (CLAFM) experiment to monitor the dynamics of CHIKV-LP binding to MXRA8-expressing live cells. An AFM tip was coated with fluorescent CHIKV-LPs (C-Env-Ruby3) and engaged with HT1080 cells expressing MXRA8-GFP. MXRA8-GFP intensity at particle-binding sites over time was quantified by confocal microscopy. Scale bar, 10 µm. D) Representative snapshots of MXRA8-GFP dynamics at CHIKV-LP contact sites in the ROI in C. Yellow arrows point to the reorganization of MXRA8-positive signal at the CHIKV-LP binding site. Scale bar, 2 µm. E-F) Kymograph analysis along the blue arrow in D (E) and average fluorescence intensity of CHIKV-LP and MXRA8-GFP signal along the yellow dashed rectangle in E (F). Vertical scale, 88 sec. Horizontal scale, 1 µm. G) Quantification of MXRA8-GFP intensity at CHIKV-LP binding sites as a function of the particle contact time (seconds) from three biological replicates. H) Schematics of the experimental setup consisting of HT1080 cells (yellow) expressing MXRA8-GFP (green) or its mutant at residue R97A (magenta) and the addition of a blocking antibody for the envelope glycoproteins (black) with an anti-E2 antibody (blue). Infection of parental HT1080 cells (HT1080) and HT1080 cells expressing MXRA8-GFP (+MXRA8) or the R97A mutant (+MXRA8 R97A) with CHIKV bearing a Nanoluc reporter at a MOI of 1. Luminescence was analyzed at 24h post-infection. Data show the mean ± s.d., from three biological replicates. One-way ANOVA: **P < 0.01; ns P > 0.05. I) Graph showing the MXRA8-GFP intensity at CHIKV-LP contact sites in HT1080 in the MXRA8 or mutant R97A condition and CHIKV-LPs pre-treated with an anti-E2 antibody. Data are mean ± s.d., from two biological replicates. One-way ANOVA: ****P < 0.0001; n.s. P > 0.05.

Next, we investigated the dynamics of CHIKV-LP association with MXRA8 in human epithelial HT1080 cells, which do not express endogenous MXRA8 (*12*), after transfecting them with MXRA8-GFP. Flow cytometry confirmed that transduced HT1080 cells stably expressed MXRA8-GFP at levels comparable to those in cell lines that express MXRA8 endogenously, such as RPE-1, BJ hTert, and AB1079 (Fig. S4). To precisely control the CHIKV-MXRA8 interaction, we designed an assay in which fluorescent CHIKV-LPs were covalently immobilized at the apex of an atomic force microscopy (AFM) tip (Fig. 1C). The virus-functionalized tip was mounted on an AFM setup coupled to an inverted confocal microscope, enabling live-cell imaging by correlative light and AFM (CLAFM). To obtain a sufficient fluorescent signal from CHIKV-LPs at the binding site during time-lapse acquisition, we immobilized several particles at the tip apex using AFM tips with a radius greater than 250 nm. By bringing CHIKV-LPs into contact with the surface of HT1080 MXRA8-GFP cells under precise control of the AFM feedback system (tip engaged), we monitored MXRA8 recruitment to CHIKV-LP contact sites. Sequential dual-color imaging of CHIKV-LPs and MXRA8-GFP captured the reorganization of the MXRA8-positive signal at CHIKV-LP-binding sites (Fig. 1D-F). Using this assay, we measured MXRA8 accumulation at CHIKV-LP-binding sites as a function of particle contact time (Fig. 1G). We found that MXRA8-GFP intensity increased with CHIKV binding time, indicating a recruitment of MXRA8 to the CHIKV-LP contact site. Notably, the MXRA8 signal plateaued at CHIKV-LP contact times > 200 s (Fig. 1G and Fig. S5), suggesting restricted receptor diffusion and/or saturation of CHIKV/MXRA8 binding sites during prolonged particle contact times. To confirm that CHIKV-LP binding triggered the observed MXRA8 reorganization, we disrupted the CHIKV/MXRA8 interaction in two ways: by blocking CHIKV-LPs with a neutralizing E2 antibody or by using HT1080 cells expressing the MXRA8 R97A mutant (Fig. 1H) at levels matching the WT form (Fig. S4). The R97A substitution was reported to prevent CHIKV infection by affecting the MXRA8/CHIKV interface (*13*), which we further confirmed in the HT1080 cell model (Fig. 1H). We quantified the increase in MXRA8 intensity at CHIKV-LP contact sites (contact time, t ∼ 150 s) in HT1080 MXRA8-GFP cells after binding of intact or E2 antibody-blocked CHIKV-LPs, and in HT1080 MXRA8 R97A-GFP cells after binding of intact CHIKV-LPs (Fig. 1I). Our results showed that the increased MXRA8-GFP intensity at CHIKV-LPs contact sites observed with WT MXRA8 and intact particles was absent when the E2-neutralizing antibody was added or when we used the MXRA8 R97A-GFP mutant. Overall, these results suggest that CHIKV-LP binding specifically mediates MXRA8 recruitment and clustering at the cell surface.

### MXRA8 strengthens CHIKV attachment to the cell surface by promoting stiff linkages

To quantify the contribution of MXRA8 to CHIKV adhesion at the cell surface, we performed dynamic force spectroscopy (DFS) measurements using AFM cantilevers functionalized with single CHIKV-LPs in contact against parental HT1080 cells, which do not express MXRA8, and HT1080 cells expressing MXRA8-GFP (Fig. 2A). For each condition, we recorded force versus distance (FvD) curves in quantitative imaging (QI) mode at different pulling velocities. Then, we converted the FvD curves into force–separation curves and extracted the rupture forces associated with CHIKV-LP unbinding events at the cell surface (Fig. 2B). While unbinding events were observed in parental cells, the binding probability was 4.6-fold higher in MXRA8-expressing cells (Fig. S6). This increase in binding probability, suggests that despite the presence of non-specific interactions between the CHIKV-LPs and the cell surface, MXRA8 expression enhances adhesion, indicating the existence of MXRA8-mediated bonds. The overall distribution of rupture forces showed that MXRA8 expression increases the rupture force by ∼20% (Fig. 2A-C). This increase occurred across the entire loading rate range, being more pronounced at high loading rates (Fig. 2C), indicating that MXRA8-expressing cells form stronger bonds with CHIKV-LPs at different retraction speeds. To further characterize these unbinding events, we analyzed the stiffness of the linkage (k_linkage_), defined as the molecular linkage established between CHIKV-LPs and cell surface components they attached to (Fig. 2D). We found that while at slow pulling rates there is no significant difference in k_linkage_ between parental cells and MXRA8-expressing cells, at higher pulling rates k_linkage_ was 2.6-fold stiffer in cells expressing MXRA8, rising from 1.9 pN/nm to 4.9 pN/nm. This suggests that the CHIKV-LP-MXRA8 interaction is mediated by a stiffer molecular linkage, likely via cooperative interactions, than that of the non-specific interaction between CHIKV-LPs and the plasma membrane.

**Figure 2.**
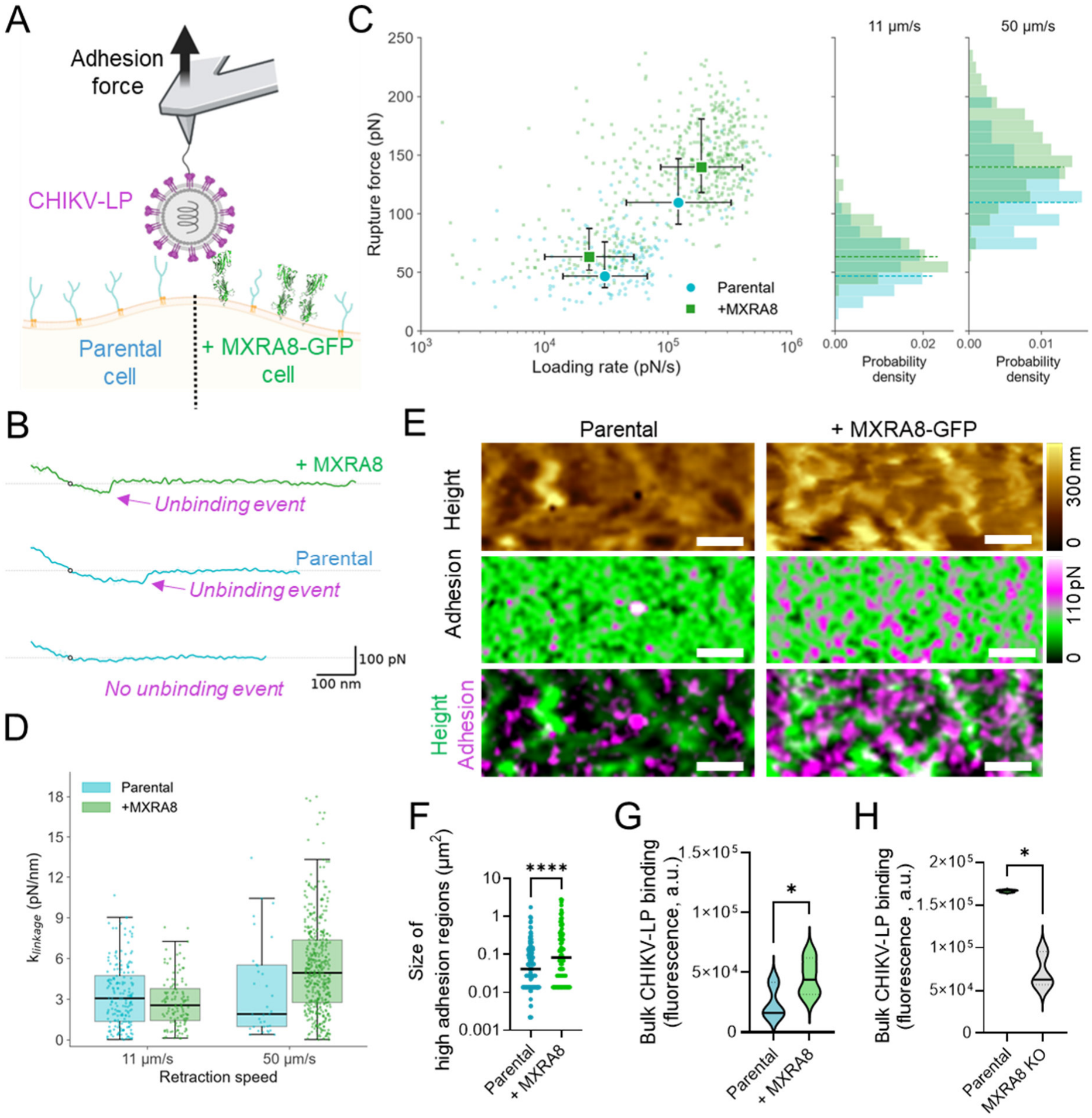
Quantification of CHIKV particle binding to host cells using AFM DFS and recognition imaging, and bulk binding assays. A) Schematics of the characterization of single CHIKV-LP binding to HT1080 parental cells or expressing MXRA8-GFP by AFM dynamic force spectroscopy (AFM-DFS). B) Representative retraction traces from force versus distance (FvD) curves showing single unbinding events between a CHIKV-LP-functionalized AFM tip and the cell surface of HT1080 cells (parental, in cyan) and HT1080 cells expressing MXRA8-GFP (+MXRA8, green). The arrow in magenta highlights an unbinding event. The slope between the contact point (indicated by the open circle) and the rupture event represents the stiffness of the molecular linkage. C) Rupture force (pN) versus loading rate (pN/s) for HT1080 parental cells (cyan) or expressing MXRA8-GFP (green). Each symbol represents a single unbinding event. Large symbols show the peak of the most probable rupture force (mode) versus the geometric mean of the loading rate. Error bars represent the 68% range of the fits and ± 1 s.d. of log10 loading rate. Right panels show the force histograms at low and high pulling rates (11 µm/s and 50 µm/s). Dashed lines show the peak of rupture forces: 47 pN (n = 181 FvD curves) and 64 pN (n = 121 FvD curves) at 11 µm/s; and 110 pN (n = 35 FvD curves) and 140 pN (n = 428 FvD curves) at 50 µm/s pulling rates, for parental cells (cyan) or expressing MXRA8-GFP (green), respectively. p < 0.0001 at both speeds from Mann-Whitney t-test. D) Box plot of the linkage stiffness (k_linkage_) after correction for the cantilever spring (k_c_)constant at 11 µm/s and 50 µm/s pulling speeds for HT1080 (parental, in cyan) and HT1080 cells expressing MXRA8-GFP (+MXRA8, green). Boxes show the median and interquartile range. Each dot corresponds to individual unbinding events. Median of k_linkage_ at 11 µm/s was 3.1 pN/nm (n = 181 FvD curves) and 2.6 pN/nm (n = 121 FvD curves), p > 0.1. Mann-Whitney t-test, for parental and + MXRA8 cells, respectively. The median k_linkage_ at 50 µm/s was 1.9 pN/nm (n = 35 FvD curves) and 4.9 pN/nm (n = 428 FvD curves), respectively; p < 0.01. Mann-Whitney t-test, for parental and + MXRA8 cells, respectively. E) Recognition imaging of live parental or MXRA8-GFP-expressing HT1080 cells using an AFM tip functionalized with single CHIKV-LPs to obtain the AFM topography (top) and the corresponding CHIKV-LPs adhesion map (middle). Merged image (bottom) combining height (green) and adhesion (magenta), showing the spatial localization of high-adhesion regions. Scale bar, 2 µm. F) Quantification of the size of high CHIKV-LPs adhesion regions from recognition maps obtained in parental HT1080 (WT, cyan) and HT1080 expressing MXRA8-GFP (green) using CHIKV-LPs-functionalized AFM tips. Data represent two biological replicates. Mann–Whitney test: ****P < 0.0001. G) Binding of CHIKV-LPs to parental HT1080 (blue) or HT1080 cells expressing MXRA8-GFP (green) by flow cytometry. Data represent three biological replicates. Mann–Whitney test: *P < 0.05. H) Binding of CHIKV-LPs to parental RPE-1 cells (green) or RPE-1 MXRA8 knock-out (KO) cells (gray) by flow cytometry. Data represent three biological replicates. Mann–Whitney test: *P < 0.05.

To further understand the enhanced adhesion mechanism, we determined how the spatial distribution of MXRA8 at the cell surface contributes to CHIKV attachment by performing AFM recognition imaging. To this end, we imaged parental and MXRA8-expressing HT1080 cells by scanning the cell surface with CHIKV-functionalized AFM cantilevers, obtaining adhesion maps corresponding to the local binding of CHIKV-LP over the cell plasma membrane (Fig. 2E-F). Our results show that MXRA8-expressing cells display larger regions with high CHIKV-LP adhesion forces (> 50 pN, corresponding to the higher breaking force obtained on MXRA8-expressing cells), as compared to parental HT1080 cells. Furthermore, we observed that high CHIKV-LP adhesion regions were often flanked by plasma membrane ruffle-like structures visible in the topography image (Fig. 2E). Overall, our observations suggest that MXRA8 facilitates CHIKV adhesion to the cell surface, likely via clusters.

Following these observations, we determined the contribution of MXRA8 to CHIKV binding at the whole-cell level by performing a bulk binding assay. To this end, we quantified the binding of fluorescent CHIKV-LPs to parental or MXRA8-expressing HT1080 cells by flow cytometry (Fig. 2G). Our data show a ∼ 2.7-fold enhancement of CHIKV binding to cells expressing MXRA8. Conversely, MXRA8 knockout in RPE-1 cells, which endogenously express MXRA8 (Fig. S4), showed a ∼ 2.7-fold reduction in binding of fluorescent CHIKV-LPs (Fig. 2H). Overall, these results suggest that MXRA8 enhances CHIKV binding to target cells, consistent with the high local adhesion regions observed on the surface of MXRA8-expressing cells and reflecting MXRA8’s ability to form stiff linkages with CHIKV particles.

### Flotillins mediate MXRA8 endocytosis

Strong particle adhesion to cell-surface components has been shown to enhance membrane invagination and particle endocytosis, primarily via non-clathrin pathways (*18*, *19*). We therefore sought to determine the endocytic mechanism involved in MXRA8 internalization. For this, we used RPE-1 cells (Fig. S4) and compared MXRA8 internalization with that of the transferrin receptor (TfR), the prototypical cargo of the clathrin-dependent endocytic pathway (*20*). We performed continuous co-uptake assays with transferrin-TRITC (Tf-TRITC) and either an anti-MXRA8 antibody targeting the extracellular region of MXRA8 or Tf-Biotin as a positive co-localization control. MXRA8 and Tf did not co-localize during the early stages of endocytosis (Fig. 3A and Fig. S7). Furthermore, siRNA-mediated depletion of AP-2 to perturb clathrin-mediated endocytosis did not significantly affect anti-MXRA8 antibody uptake, in contrast to Tf uptake (Fig. 3B). The same trend was observed in other cell types (Figure S8). Together, these findings indicate that MXRA8 appears to be a non-clathrin endocytic cargo.

**Figure 3.**
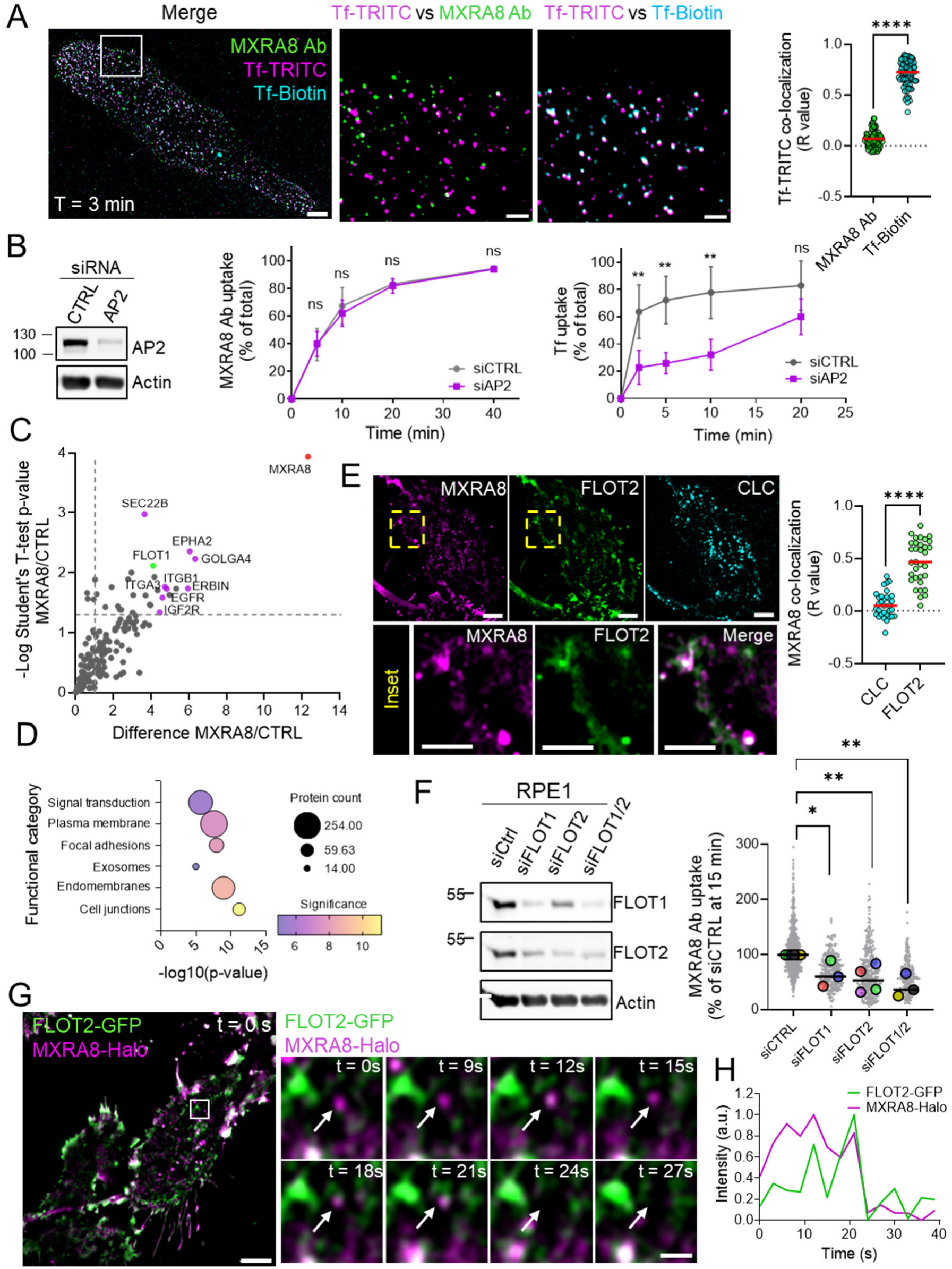
Identification of the MXRA8 endocytic mechanism. A) Fluorescence microscopy images showing continuous co-uptake of Transferrin (Tf)-TRITC (magenta) with anti-MXRA8 antibody (Ab, green) or Tf-Biotin (cyan) over 3 min. Co-localization was quantified between Tf-TRITC and MXRA8 (green), and between Tf-TRITC and Tf-Biotin (cyan), using Pearson’s correlation coefficient (R value). Each condition includes n > 100 cells from two independent experiments. The mean is shown in red. Mann–Whitney test: ****P < 0.0001. B) RPE-1 cells treated with control siRNA (siCTRL, gray) or AP-2 siRNA (siAP-2, magenta). Western blots for AP-2 and actin show siRNA efficiency. Endocytosis of anti-MXRA8 Ab (left) and Tf (right) was measured by a loss-of-surface assay using flow cytometry. Data represent three biological replicates. One-way ANOVA: **P < 0.01; ns P > 0.05. C) Mass spectrometry identification of MXRA8 proximal interactors. The plot shows identified proteins (gene names), with –log10 (p-value) on the y-axis and the average fold change (log2) in protein abundance in MXRA8-TurboID samples versus TurboID controls on the x-axis. Data represent three biological replicates. Selected proteins significantly enriched in the MXRA8-TurboID condition are shown in magenta; MXRA8 (bait protein) is shown in red, and FLOTILLIN 1 (FLOT1) in green. D) Gene Ontology cellular component enrichment of MXRA8 BioID hits, showing functional categories, enrichment significance (-log10 p-value), and the number of BioID hits. E) Live-cell TIRF images of RPE-1 cells transfected with MXRA8-Halo (labeled with Janelia Fluor 646 HaloTag ligand, magenta), GFP-FLOT2 (green), and mCherry-clathrin light chain (CLC, cyan). Co-localization between MXRA8 and FLOT2 (green) or CLC (cyan) was quantified (n > 30 cells, two biological replicates). The mean is shown in red. Mann–Whitney test: ****P < 0.0001. F) RPE-1 cells treated with control siRNA (siCTRL, gray), FLOT1 siRNA (siFLOT1), FLOT2 siRNA (siFLOT2), or both (siFLOT1/2). Western blots for FLOT1, FLOT2, and actin show siRNA efficiency. Notice that knocking down one of each Flotillin leads to a decrease in the other from, as they reciprocally affect their stability according to (*27*). Continuous uptake of anti-MXRA8 Ab at 15 min was quantified by confocal microscopy and plotted relative to the siCTRL percentage at 15 min. Each color represents a biological replicate. One-way ANOVA: **P < 0.01; *P < 0.05. G) Live-cell TIRF microscopy showing co-localization of MXRA8-Halo (magenta) and FLOT2-GFP (green) before internalization from the plasma membrane (white circles). Scale bars, 10 μm (overview) and 2 μm (insets). Separated acquisition channels are shown in Figure S11. H) Mean fluorescence intensity of MXRA8-Halo (magenta) and FLOT2-GFP (green), measured over time within the region of interest pointed by the white arrow in G.

To identify components of the MXRA8 endocytic machinery, we used MXRA8-TurboID as bait for biotin-dependent proximity labeling (BioID; Fig. S9). Proteomic analysis identified several significantly enriched proteins (Fig. 3C). Gene Ontology analysis of the enriched interactome showed that most of these proteins are involved in signal transduction and membrane organization (Fig. 3D). Flotillin-1 was among the top membrane-trafficking hits (Fig. 3C), and its interaction with MXRA8 was validated by co-immunoprecipitation (Fig. S9C). Notably, flotillin-1 (FLOT1) and flotillin-2 (FLOT2) are membrane-associated scaffold proteins that heterodimerize to form cage-like complexes on membranes (*21–24*). These complexes contribute to membrane microdomain organization, the internalization of specific plasma-membrane cargoes, and membrane trafficking. We therefore investigated whether flotillins contribute to MXRA8 internalization. Live-cell TIRF imaging of steady-state plasma membrane organization revealed significantly greater colocalization of MXRA8 with flotillins than with clathrin-positive structures (Fig. 3E). To assess the functional role of flotillins in MXRA8 internalization, we systematically depleted FLOT1, FLOT2, or both using siRNA. Flotillin depletion markedly reduced MXRA8 internalization after 15 min of continuous anti-MXRA8 antibody uptake (Fig. 3F and Fig. S10). Live-cell TIRF imaging further showed synchronous co-distribution of MXRA8-Halo and FLOT2-GFP-positive membrane microdomains, with the recruitment of FLOT2-GFP to MXRA8 clusters, their co-trafficking and disappearance from the cell membrane, which suggests their co-endocytosis (Fig. 3G-H, Fig. S11, and Movie 1). Collectively, these findings indicate that MXRA8 is a cargo that preferentially exploits the flotillin machinery for internalization under steady-state conditions.

### MXRA8 and flotillins co-organize within membrane invaginations

Flotillins have been previously implicated in endocytosis (*21*, *22*), and recent cryo-electron microscopy studies have resolved the architecture of flotillin complexes (*22*, *25*, *26*). Yet, how these assemblies are organized within functional endocytic structures remains unclear. We therefore set out to determine the nanoscale organization of flotillin-positive structures at the plasma membrane. We used C2C12 myoblasts stably expressing FLOT2-GFP, as previously reported (*23*), and unroofed the cells to expose the cytoplasmic face of the plasma membrane while preserving native membrane-associated structures, following established methods (*28*, *29*). This approach enabled direct visualization and quantitative structural analysis of fluorescently identified flotillin-positive structures. Correlative confocal and AFM imaging of unroofed FLOT2-GFP C2C12 myoblasts previously transfected with MXRA8-Halo revealed the distribution of MXRA8 and flotillin-positive structures, along with the topography and height of membrane invaginations across the plasma membrane (Fig. 4A-B). Quantitative analysis of the correlative datasets showed that MXRA8-positive structures alone (i.e., without FLOT2-GFP co-occurrence) had an apparent height equivalent to the plasma membrane topography (i.e., background). By contrast, FLOT2-positive invaginations, which we defined as the membrane structures extending from the plasma membrane plane toward the cytosolic face, formed a distinct population with reproducible topographical parameters, with an average height of 205 ± 105 nm (mean ± s.d.; Fig. 4B–C). Structures positive for both MXRA8 and FLOT2 had an apparent height of 203 ± 101 nm (mean ± s.d.), which was significantly greater than that of MXRA8-positive structures alone in randomly selected membrane regions (Fig. 4C). These findings indicate that FLOT2 signal is generally associated with membrane invaginations, whereas MXRA8 is not. Hence, MXRA8 association with invaginations appears to occur preferentially when it co-localizes with flotillin-positive structures.

**Figure 4.**
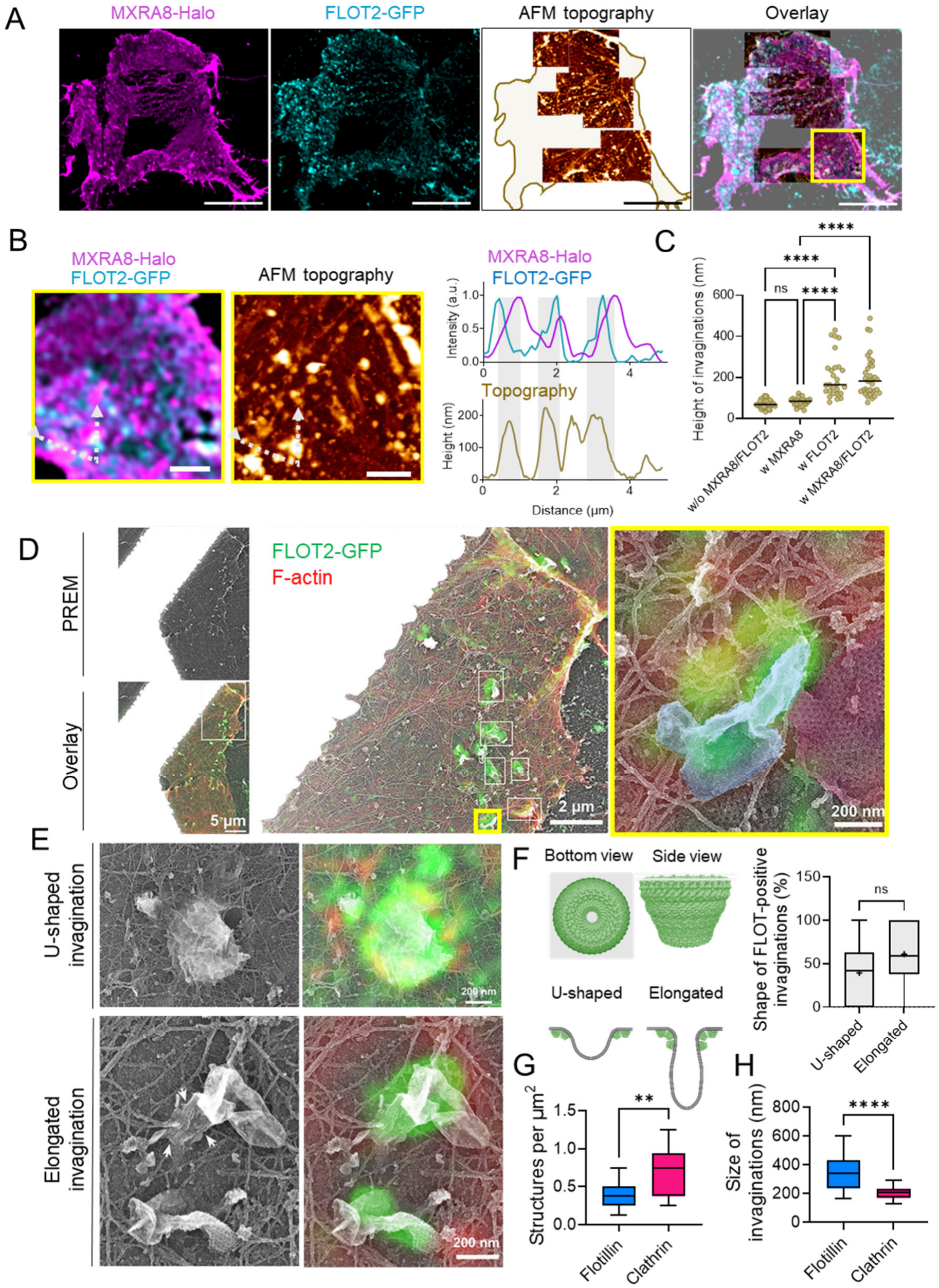
Structural analysis of membrane invaginations positive for MXRA8 and flotillins. A) Correlative confocal and AFM images showing the topography of the plasma membrane in unroofed C2C12 cells and the intensity of MXRA8-Halo (labeled with Janelia Fluor 646 HaloTag ligand, magenta) and FLOT2-GFP (cyan). Scale bar, 10 μm. B) Magnification of the ROI in A (yellow), with the corresponding intensity and height profiles along the white dashed arrow. In gray, regions with height profiles co-occurring with the MXRA8-Halo and FLOT2-GFP signal. C) AFM quantification of membrane invagination height at different locations on the plasma membrane of unroofed C2C12 cells: without (w/o) MXRA8 or FLOT2 signal, with MXRA8 signal only, with FLOT2 signal only, and with both MXRA8 and FLOT2 signals. Data represent three biological replicates. One-way ANOVA: ****P < 0.0001; ns, P > 0.05. D) Correlative Airyscan and PREM images of unroofed C2C12 cells expressing FLOT2-GFP (green) and stained for F-actin (phalloidin, red). The yellow box shows a magnified region with a representative FLOT2-positive invagination (highlighted in blue and co-localizing with the green signal) and clathrin-positive structures (highlighted in pink). Scale bars: 5 μm (overview), 2 μm (inset), 200 nm (magnification). E) Representative morphologies of FLOT2-positive invaginations: U-shaped and elongated. Scale bar, 200 nm. F) Schematic model showing bottom and side views of the FLOT1/FLOT2 complex, based on (*25*) (PDB: 9BQ2), and its presumed localization at the base of membrane invaginations, based on the images in E. Quantification of the frequency of flotillin-positive U-shaped and elongated invaginations. Data represent two biological replicates. Mann–Whitney test: ns, P > 0.05. G-H) Quantification of the number of flotillin-positive (blue) and clathrin-positive (pink) structures per μm² (G) and their projected size (fitted to a circle, in nm) (H). Data represent two biological replicates and 20 cells. Mann–Whitney test: ****P < 0.0001, **P < 0.01.

To further resolve the ultrastructural organization of flotillin-positive structures at the plasma membrane, we used correlative confocal/Airyscan and Platinum Replica Electron Microscopy (CLEM) (Fig. 4D-E). CLEM imaging showed that fluorescently identified flotillin-positive invaginations (highlighted in blue) are spatially distinct from characteristic clathrin-coated lattices (highlighted in pink) and have a distinctive, elongated U-shaped membrane morphology. Notably, in elongated invaginations, the FLOT2 signal appeared shifted toward one end of the structure. This asymmetric distribution, especially evident in elongated invaginations, suggests that flotillin assemblies may preferentially localize to the base or neck of the invagination (Fig. 4F). Quantitative analysis of CLEM images showed that flotillin-positive membrane morphologies occurred randomly across the cell membrane (Fig. 4F, right panel). This suggests that U-shaped and elongated invaginations may represent different stages of the same membrane deformation process or that they involve distinct membrane-remodeling machinery. Despite FLOT2-GFP expression, CLEM images showed significantly fewer flotillin-positive structures than clathrin-coated structures across the plasma membrane (Fig. 4G), consistent with the housekeeping role of clathrin-mediated endocytosis under steady-state conditions. We estimated the apparent sizes of flotillin and clathrin structures by fitting an ellipsoid at the base of each membrane invagination. On average, flotillin-positive invaginations were ∼ 1.6-fold larger than clathrin structures (Fig. 4H). Collectively, these observations confirm that clathrin- and flotillin-positive structures are distinct membrane-remodeling entities, differing not only in protein composition but also in their nanoscale organization.

### Flotillins promote MXRA8-dependent CHIKV entry and infection

Next, we examined the role of flotillins in CHIKV infection and asked whether other arthritogenic alphaviruses, like MAYV that also rely on MXRA8 for entry (*12*), hijack flotillins. Infection assays in FLOT1/2-depleted RPE-1 cells (a model suitable for CHIKV infection based on (*30*) and our findings on MXRA8 endocytosis and expression in Fig. 3 and Fig. S4) showed a 3- to 2-fold reduction in CHIKV and MAYV infection at both tested multiplicities of infection (MOI) (Fig. 5A). By contrast, infection by Sindbis virus (SINV), which is an encephalitic alphavirus reported to infect cells independently of MXRA8 (*12*), was not significantly reduced by flotillin depletion. Together, these results suggest that flotillins may be an essential component of the MXRA8-dependent alphavirus entry machinery.

**Figure 5.**
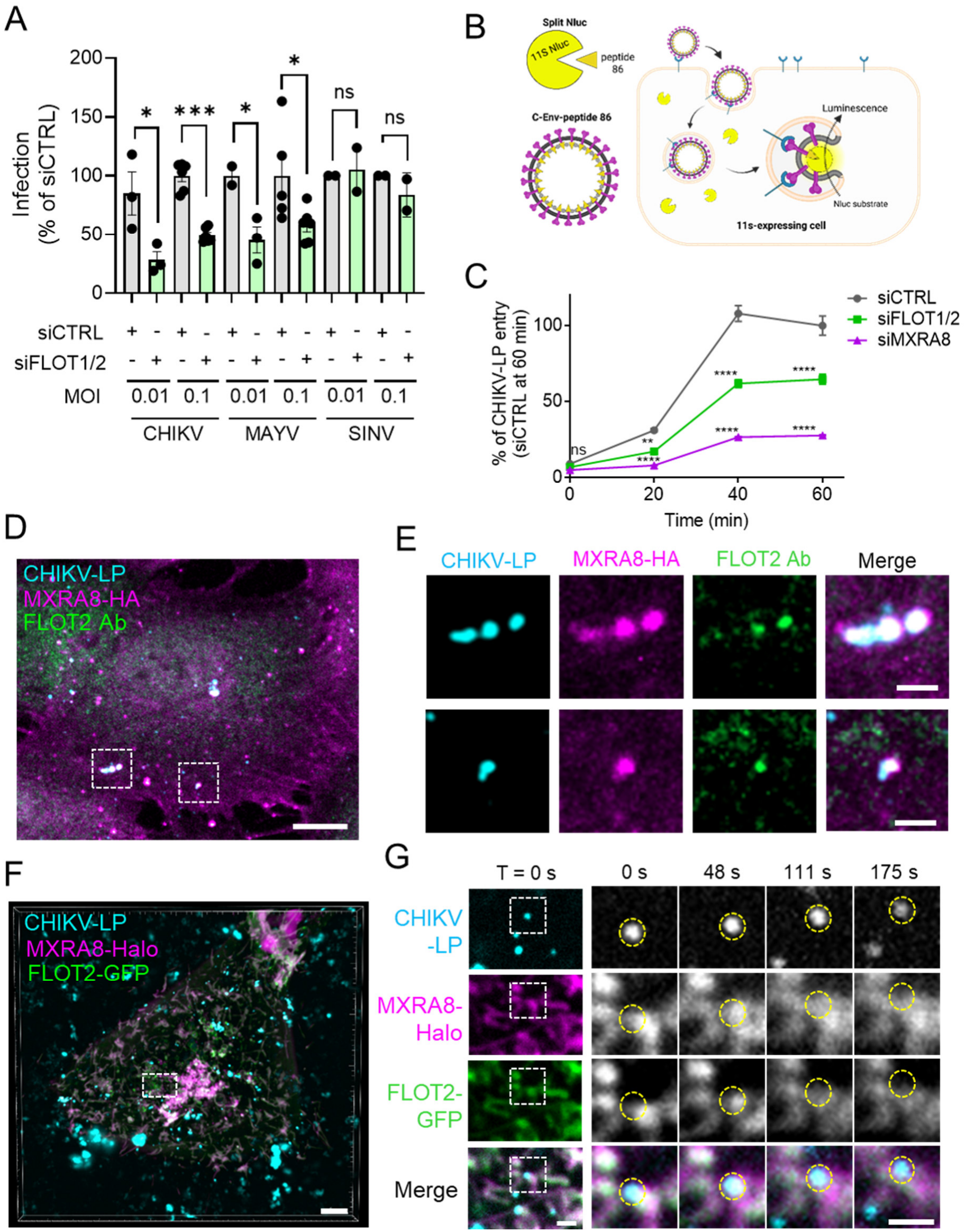
Flotillins regulate the early stages of CHIKV infection. A) Infection by arthritogenic alphaviruses (CHIKV and Mayaro virus, MAYV) and the encephalitic alphavirus Sindbis virus (SINV) at different multiplicities of infection (MOIs), quantified using a luciferase reporter in RPE-1 cells treated with siRNA CTRL (gray) or siFLOT1/2 (green). Results are plotted relative to the percentage of siCTRL. Data represent three replicates. One-way ANOVA: ****P < 0.0001; **P < 0.01. B) Schematic of the split Nluc complementation assay used to monitor early stages of virus infection (i.e., entry and endosomal escape) with CHIKV-LPs in live cells. RPE-1 cells expressing Nluc-11S are exposed to CHIKV-LPs (C-Env fused to peptide 86 at E1, facing the capsid). After particle entry, fusion of C-Env-peptide 86 with the endosomal membrane allows peptide 86 to complement 11S Nluc. This is monitored by measuring luminescence in the presence of a cell-permeable Nluc substrate. C) Quantification of CHIKV-LP entry using the split Nluc assay in Nluc-11S-expressing RPE-1 cells treated with siRNA CTRL (gray), MXRA8 (magenta), or FLOT1/2 (green). Luciferase units were normalized to total CHIKV-LP binding at the cell surface at 4°C and plotted relative to the siCTRL condition at 60 min. Data represent three biological replicates. One-way ANOVA: ****P < 0.0001; **P < 0.01. D) Confocal image of RPE-1 cells exposed to CHIKV-LPs (cyan) for 30 min after transfection with MXRA8-HA (magenta), stained with an anti-HA antibody, and labeled for endogenous FLOT2 (green). Scale bar, 10 µm. E) Magnified regions from D showing co-localization of CHIKV-LPs (cyan), MXRA8-HA (magenta), and endogenous FLOT2 (green). Scale bar, 2 µm. F) 3D time-lapse imaging of CHIKV-LPs (cyan), MXRA8-Halo (labeled with Janelia Fluor 646 HaloTag ligand, magenta), and FLOT2-GFP (green) in RPE-1 cells. Overview of the top of the cell (Z = top plane) at T = 0 min. Magnification of the top (Z = top plane). Scale bars: 5 µm (overview) and 1 µm (ROIs). G) Time series from the boxed area in F, showing magnified images of CHIKV-LPs (cyan), MXRA8-Halo (magenta), and FLOT2-GFP (green) in live RPE-1 cells. Scale bar, 1 µm. Intensity profiles of CHIKV-LPs relative to MXRA8-Halo and FLOT02-GFP signal for different time points acquired on distinct viral particles are shown in Fig. S14.

To further establish the functional relevance of flotillins in MXRA8-dependent CHIKV entry, we adapted a quantitative split NanoLuciferase (Nluc) complementation assay, based on (*31*, *32*). Briefly, we generated CHIKV-LPs containing the Nluc peptide 86 in place of the Ruby3 tag (Fig. 1A) and added them to RPE-1 cells stably expressing the complementary Nluc 11S fragment in their cytoplasm (Fig. 5B). As previously reported for viral pseudoparticles (*33*), peptide 86 is incorporated into the capsid and complements cytosolic Nluc 11S only after endosomal escape. This occurs when fusion of the viral envelope with the endosomal membrane exposes the viral nucleocapsid to the cytoplasm, downstream of CHIKV endocytosis. In the presence of a live-cell-permeable luciferase substrate, complementation between Nluc 11S and peptide 86 produces a luminescence signal should quantitatively report productive viral entry, as previously described (*31*). Indeed, we confirmed that inhibition of endosomal acidification with bafilomycin A1 and NH₄Cl markedly reduced the kinetics of CHIKV-LP endosomal escape in our assay (Fig. S12), consistent with the requirement for low endosomal pH to trigger CHIKV membrane fusion and cytosolic delivery (*2*, *10*). Using this assay, we found that siRNA-mediated depletion of either MXRA8 or FLOT1/2 reduced CHIKV-LP endosomal escape (Fig. 5C and Fig. S13). This effect was particularly pronounced after MXRA8 siRNA treatment, consistent with the reported role of MXRA8 as an entry receptor (*12*) (Fig. 3F). Together, these results suggest that flotillins facilitate the early stages of CHIKV infection by promoting efficient endosomal escape.

Finally, we examined the spatial relationship between MXRA8 and flotillins during CHIKV entry. To this end, we continuously fed fluorescently labelled CHIKV-LPs, as described in Fig. 1, for < 30 min at 37°C and monitored their localization by confocal microscopy. Immunofluorescence analysis of fixed RPE-1 cells revealed endogenous FLOT2 accumulation at sites positive for both CHIKV-LPs and MXRA8-HA (Fig. 5D-E). In parallel, live-cell imaging showed that CHIKV-LPs, MXRA8-Halo, and FLOT2-GFP signals co-distributed within membranous structures over time (i.e., ≥ 6 min time frames) (Fig. 5F-G, Fig. S14, and Movie 2). Together, these findings indicate that flotillins spatially and dynamically associate with CHIKV-LPs and MXRA8, consistent with their functional role in the early stages of viral entry.

## DISCUSSION

In this study, we investigated the CHIKV binding and endocytosis in target cells through the entry receptor MXRA8. We combined fluorescent CHIKV-LPs, covalently attached to the apex of an AFM tip, with cell-based AFM approaches to characterize MXRA8 reorganization at the cell surface and quantify the kinetics of CHIKV–MXRA8 binding. Using correlative light-AFM microscopy we show that CHIKV-LP binding triggers a dynamic MXRA8 accumulation at the particle-cell contact site. We show that MXRA8 clustering reaches a plateau at ∼200 s, suggesting saturation of CHIKV/MXRA8 binding sites and/or restricted receptor diffusion due to stronger adhesion between virus particles and cell-surface components and/or receptor trapping in membrane folds beyond this contact time.

Using dynamic force spectroscopy (DFS) AFM, we further monitor the molecular interactions during CHIKV-LP binding to cells that express or do not express MXRA8. Our results show that MXRA8-expressing cells form stronger bonds with individual viral particles, reaching rupture forces up to ∼ 140 pN at pulling rates of 50 µm/s, which is similar to other adhesion bonds, like integrins(*34*), suggesting a specific interaction. This behavior was independent of the retraction speeds tested, indicating a molecular signature of virus-cell surface interactions. We also show that CHIKV forms soft linkages with cells that do not express MXRA8, whereas MXRA8 expression produces 2.6-fold stiffer anchoring of CHIKV particles. This increase may be indicative of bond rupture in parallel, each bond adding stiffness rather than sharing the load equally. Indeed, cooperative bond rupture has been shown to be more frequent at higher velocities(*35*), as we observe. Hence, our results are consistent with two to three bonds acting together and agree with the MXRA8/CHIKV stoichiometry reported in cryo-EM studies (*13*, *14*). Nevertheless, the behavior observed in MXRA8-expressing cells would likely be enhanced by changes in membrane organization that increase receptor clustering and mobility, thereby making simultaneous formation of multiple contacts with the viral envelope more likely. This interpretation aligns with our recognition mapping using CHIKV-functionalized AFM tips, which shows that MXRA8 promotes regions of high viral adhesion at the cell surface or clusters, and is also consistent with our bulk binding assays, which indicate that MXRA8 expression enhances CHIKV binding to target cells. This enhanced adhesion of CHIKV in MXRA8-expressing cells contrasts with recent dynamic force spectroscopy findings for herpesvirus, in which the binding valency of envelope glycoproteins negatively regulates their binding to cell-surface glycosaminoglycans (GAGs)(*36*). In this model, low-affinity glycan interactions promote viral lateral mobility, enabling a “key-and-lock” mode of entry in which multiple envelope glycoproteins engage sequentially to reach the target cell’s intracellular space. By contrast, our findings suggest that CHIKV might use a streamlined entry mechanism, at least in MXRA8-expressing cells, consistent with reports showing that strong particle adhesion, as we observe (Fig. 2), enhances membrane invagination and endocytosis (*18*, *19*). This efficient binding and entry may indicate that, beyond interactions with cell-surface receptors, CHIKV tropism might also be shaped by post-entry determinants, such as directing incoming particles to permissive compartments or evading innate immune responses, as observed in human keratinocytes (*37*, *38*). Accordingly, the molecular identity of endocytic carriers that enable viral fusion and genome release might strongly influence CHIKV infection efficiency.

Endocytosis of CHIKV and other alphaviruses has been essantially reported to be clathrin-mediated(*39*, *40*). Our results indicate that flotillin-positive carriers can also serve as entry compartments for CHIKV and alphaviruses that are MXRA8-dependent. FLOT1 and FLOT2 form hetero-oligomeric complexes that associate with sphingolipid-rich membranes (*21*, *26*). Flotillins have previously been described as promoting receptor clustering at the plasma membrane (*41*) and facilitating the non-clathrin micropinocytic entry of several transmembrane proteins, including AXL (*42*), a known cell factor reported to stimulate CHIKV infection (*2*). Our live-cell confocal and TIRF imaging show that MXRA8 and flotillins dynamically associate at the plasma membrane in the absence of CHIKV and are internalized together under non-stimulated conditions. These observations align with our findings that flotillins function in MXRA8 endocytosis and support a model in which their physiologic association may link non-clathrin endocytosis to alphavirus entry and infection through MXRA8 linkages. The 44-mer flotillin structures form larger flotillin oligomers exceeding 200 nm in diameter, potentially serving as scaffolds for membrane remodeling and endocytic site formation at the plasma membrane (*25*, *26*). In this role as membrane-organizing scaffolds, flotillins may facilitate the clustering of entry receptors and associated host factors (such as AXL(*24*)), including signaling complexes and trafficking machinery relevant to virus entry. Consistent with this, our CLAFM data from unroofed cells revealed that MXRA8-positive membrane invaginations were almost always associated with FLOT2-positive structures, whereas FLOT2-positive invaginations frequently occurred independently of MXRA8 signal (Fig. 4A-C). This finding suggests that, under steady-state conditions, MXRA8-positive invaginations are not induced by the receptor itself and may instead require association with flotillins. Although recent cryo-EM studies have revealed the ultrastructure of flotillin complexes (*25*, *26*), it remained unclear how flotillin-positive carriers might originate at the plasma membrane. Notably, our CLEM data show that flotillins often appear concentrated at the base of membrane invaginations, while the membrane elongates away from the FLOT2-positive signal (Fig. 4D-E). This observation suggests that flotillin assemblies may define the initiation site of membrane curvature, although further studies are needed to support this model. Importantly, our results show that flotillin-positive invaginations are spatially separated from clathrin-coated structures and fundamentally differ from them: their architecture is primarily membranous rather than based on assembly of a rigid protein lattice (Fig. 4D). Together, these findings support the involvement of flotillins in endocytic processes that may operate mechanistically in parallel to clathrin, as previously suggested (*22*).

Here, we show that flotillins play a functional role in the early stages of CHIKV infection by promoting efficient endosomal escape downstream of particle entry. This finding is consistent with flotillin’s role in MXRA8 endocytosis (Fig. 3F) and may also reflect additional mechanisms related to their functions in membrane organization and endosomal trafficking (*26*, *42*). Previous studies have shown that CHIKV entry and infection require endosomal acidification (*43*). Notably, flotillin-associated membrane microdomains control vATPase assembly in macrophage phagolysosomes (*44*). Furthermore, flotillin oligomers may create a permissive environment by concentrating lipids that could promote local production of bioactive lipids that directly influence membrane curvature or recruit the endosomal machinery involved in virus uptake. In particular, flotillins have been shown to favor the production of sphingosine-1-phosphate (*45*), which has been proposed to associate with tubular endocytic intermediates (*46*).

Based on these observations, we propose that MXRA8 enables stiff virus-receptor linkages that couple CHIKV to an unconventional, flotillin-mediated endocytic pathway that may begin with a feedback mechanism (Fig. 6): 1) flotillin-driven membrane organization facilitates 2) MXRA8 clustering, which 3) increases the likelihood of stiff linkages forming between the viral particle and the surface of MXRA8-expressing cells, thereby 4) strengthening local adhesive forces between the cell and the viral particle. This strong particle adhesion to the cell surface may help to facilitate membrane invagination and initiate particle uptake, based on previous reports (*18*, *19*), and hence, 5) the formation of a flotillin-mediated invagination to support particle endocytosis. These invaginations may, in turn, affect receptor clustering and mobility. Furthermore, it may be possible that pre-existing MXRA8/FLOT2-positive invaginations in the plasma membrane enhance the initial steps (1–4) to facilitate CHIKV particle internalization. In conclusion, our work provides understanding of the precise nanoscale dynamics, mechanics and molecular mechanisms underlying CHIKV entry through flotillin-driven unconventional endocytosis in MXRA8-expressing cells. This knowledge is essential for elucidating host determinants of tropism and pathogenesis and for identifying antiviral targets.

**Figure 6.**
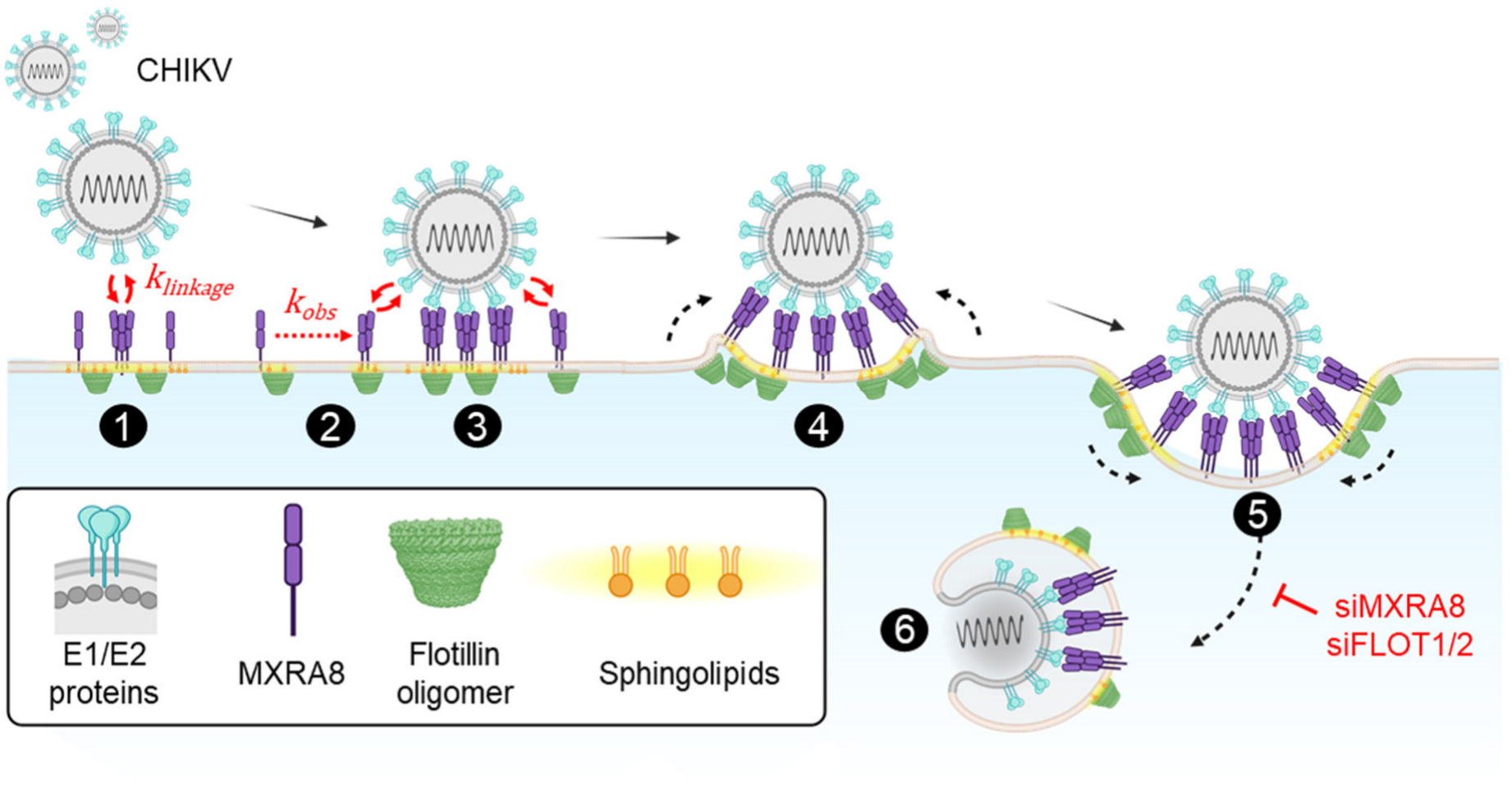
Proposed model of MXRA8-mediated entry of CHIKV by unconventional endocytosis. 1) At steady state, MXRA8 and flotillins co-distribute at the plasma membrane. On membranes, flotillin 1/2 exist as heterodimers or assemble into oligomers forming 44-mer cages or smaller subcomplexes (*25*, *26*, *47*), and are reported to associate with sphingolipid-rich microdomains (*48*). Notice that for drawing purposes only the 44-mer complex is shown in green, although it cannot be excluded the presence of other for flotillin assemblies in the model. CHIKV particles establish stiff linkages (k_linkage_) with MXRA8-expressing cells, consistent with the reported direct interaction of MXRA8 with E2-E1 heterodimers within trimeric spikes (*49*). 2) MXRA8 accumulates at CHIKV binding sites. at Flotillin oligomerization at the membrane might enhance MXRA8 recruitment rate (k_obs_) and clustering, as observed for other membrane cargoes such as AXL using optogenetics (*24*). 3) MXRA8 clustering should promote regions of high viral adhesion (due to stiff k_linkage_) at the cell surface, thereby enhancing CHIKV binding to target cells. 4) Enhanced CHIKV particle adhesion in MXRA8-expressing cells likely favors local membrane wrapping of viral particles, since strong particle adhesion via multivalent interactions has been shown to enhance membrane invagination and particle endocytosis via non-clathrin pathways (*18*, *19*). 5) Consistent with this model, our results show that depletion of MXRA8 and/or FLOT1/2 in susceptible cells impairs CHIKV particle uptake by non-clathrin endocytosis and 6) endosomal escape.

## MATERIALS AND METHODS

### Antibodies and reagents

Primary antibodies used in this study: Anti-transferrin receptor (TfR; Santa Cruz Biotechnology, Cat. # 13-6800, Lot C0909, 1:500), Mouse anti-AP-2 (BD Biosciences, Cat. # 610501, Lot 8134925, 1:1000), Mouse anti-MXRA8 (MBL, Cat. # W040-3, Lot 004, 1:1000), Mouse anti-envelope E1 antibody (Novusbio, Cat. # MAB97792, clone 988122, 1:500), Rabbit anti-capsid antibody (Novusbio, Cat. # NBP3-13436, 1:2000), Mouse anti-Flotillin-1 (BD Biosciences, Cat. # 610820), Rabbit anti-Flotillin-2 (Cell Signaling, Cat # 3436). Secondary antibodies used: HRP-conjugated antibody (Jackson Immunoresearch, 1:10000), anti-Mouse secondary antibody, DyLight™ 800 4X PEG (Invitrogen, Cat. # SA5-35521, 1:15000), anti-Rabbit secondary antibody, DyLight™ 680 (Invitrogen, Cat. # 35568, 1:15000) and Streptavidin-Alexa 647 (Invitrogen, Cat # S21374, 1:2000).

Biotinylated transferrin (Tf-biotin) was obtained from Sigma (Cat. # T3915) and TRITIC-transferrin (Tf-TRITC) was obtained from Molecular Probes (Cat. # T2872). The Janelia Fluor® 646 HaloTag® Ligand was purchased from Promega.

### DNA constructs and lentiviral production

pRRL.sin.cPPT.SFFV-EGFP/IRES-puroR was kindly provided by C. Goujon (IRIM, CNRS UMR9004, Montpellier, France). The MXRA8-GFP vector was obtained from Montpellier Genomic Collection (MGC, BioCampus). The GFP was replaced by a GFP-delta-ATG using these primers: 5′-*gtatatatatGGATCCGTGAGCAAGGGCGAGGAG*-3′ and 5′-*CTCACATTGCCAAAAGACG*-3′. The GFP-delta-ATG fragment replaced the GFP-fragment in pRRL.sin.cPPT.SFFV-EGFP/IRES-puroR using a BamHI-XhoI digestion. Human MXRA8 CDS was amplified with primers: 5′-*CTATATATATACCGGTCATGGCGCTGCCATCCCG*-3′ and 5′-*CAATATATAAGGATCCTGAACCTCCGCCGTATTTGCAGTTCTCCTTCCGGAAC*-3′ and cloned into pRRL.sin.cPPT.SFFV-EGFP-delta-ATG/IRES-puroR using BamHI-BshTI to generate a fused MXRA8-GFP protein. Based on this plasmid, a Q5® Site-Directed Mutagenesis Kit (NEB #E0554) was used to generate the MXRA8-R97A mutant, using these primers: 5’-GGGCGAGCAGgcCGTGTACGAG-3’ and 5’-GCCGAGTACAAGTCCAGC-3’. Also, the MXRA8 sequence was amplified and cloned into a pCMV-HaloTag plasmid using HindIII and EcoRI enzymes. pCW57-MCS1-2A-MCS2/PuroR was a gift from Adam Karpf (Addgene plasmid # 71782 ; http://n2t.net/addgene:71782; RRID:Addgene_71782). V5-TurboID-NES_pCDNA3 was a gift from Alice Ting (Addgene plasmid # 107169 ; http://n2t.net/addgene:107169; RRID:Addgene_107169). pCW57-V5-TurboID/PuroR was obtained by amplification of V5-TurboID from V5-TurboID-NES_pCDNA3 with the following primers : V5-TurboID forward : 5’-ATTGGCTAGCGAATTCATGGGCAAGCCCATCCCC-3’ and reverse: 5’-CGGTGTCGACGAATTCTTACTTTTCGGCAGACCGC-3’ and cloned with the in-Fusion® Snap Assembly Master Mix (Takara, Cat. #638947) in the pCW57-MCS1-2A-MCS2/Puro linearized using EcoR1. pCW57-MCS1-P2A-MCS2/Neo was a gift from Adam Karpf (Addgene plasmid # 89180 ; http://n2t.net/addgene:89180; RRID:Addgene_89180). pCW57-TurboID-HA/NeoR and pCW57-TurboID-MXRA8-HA/NeoR were obtained by amplification of TurboID and MXRA8 from respectively. pCW57-V5-TurboID/PuroR and pRRL.sin.cPPT.SFFV-MXRA8-EGFP/IRES-puroR with the following primers : TurboID-HA forward : 5’-*GGAGAATTGGCTAGCGAATTATGGCGCTGCCATCC*-3’ and reverse : 5’-*CACCGCCACCGTATTTGCAGTTCTCCTTCCGGAAC*-3’ ; MXRA8 forward 5’-*GGAGAATTGGCTAGCGAATTATGGCGCTGCCATCC*-3’ and reverse 5’-*CACCGCCACCGTATTTGCAGTTCTCCTTCCGGAAC*-3’ ; MXRA8-TurboID-HA forward : 5’-*CTGCAAATACGGTGGCGGTGGCTCCGGAGGTGGTGGGTCCAAAGACAATACTGTGCCTCTGAAGCTG*-3’ and reverse 5’-*AATTAATTAACCGGTGTCGACGAATTCTTAAGCGTAATCTGGTACGTCGTATGGGTACTTTTCGGCAGACCGCAGACTG*-3’ and cloned with the in-Fusion® Snap Assembly Master Mix (Takara, Cat. #638947) in the pCW57.MCS1.2A.MCS2/NeoR linearized using NheI and AgeI enzymes. To generate the CHIKV-LPs, the C-E3-E2-6K-E1 polyprotein construct was generated by PCR for C-Env or by PCR with overlap extension to add the Ruby3 fluorochrome fused to the envelope E1 for C-Env-Ruby3. The gene encoding the polyprotein was amplified from the pCHIKic-3′GFP vector described in (*50*), with the following primers: the forward primer 5′-*CATGTGCGGCCGCATGGAGTTCATCCCGACGCAAAC*-3′ and the reverse primer 5′-*AGTCCTCGAGGTGCCTGCTAAACGACACGC*-3′ for C-Env or the reverse primer 5′-*GGAGCCGCCGCCGCCAGAACCACCACCAGAACCACCACCACCGTGCCTGCTAAACGACACGC*-3′ for C-Env-Ruby3. The Ruby3 fluorochrome was amplified using the forward primer 5′-*GGCGGCGGCGGCTCCGGTGGTGGTGGATCCGTGTCTAAGGGCGAAGAGCTG-*3′ and the reverse primer 5′-*CGCCTCGAGTTAATGGACACCGGGCATCTTGATG*-3′. The G4S linker sequence was added to these primers to insert the G4S linker between the envelope E1 and Ruby3 proteins. The final PCR products were digested with NotI and XhoI restriction enzymes and cloned into the mammalian expression plasmid pCAGGS. *Env-peptide 86* was generated using the forward primer 5’-*CACAGCTAGCAAGAAAGGTAAATGTGC*-3’ and the reverse primer 5’-*AGTCCTCGAGTCAGCTGATTTTCTTAAACAAGCGCCATCCACTCACGGATCCACCACCACCGGAG*-3’ and cloned into pCAGGS-C-Env-Ruby3 digested with NheI and XhoI to replace *Env-Ruby3* by *Env-peptide 86*. pEGFP-Flotillin-2-GFP, pBabe mCherry and pBabe-Flotillin2-mCherry, as reported in (*23*, *24*). To generate RPE-1 knockout cells, lentivectors coding for control sgRNAs or targeting MXRA8 sgRNAs were obtained by cloning annealed oligonucleotides in BsmBI-digested pLentiCRISPR-v2-NeoR, a gift from Caroline Goujon’s lab (IRIM, CNRS UMR9004, Montpellier, France). sgRNAs targeting MXRA8 were designed with CRISPick. The sgRNA coding sequences used were as follow: Ctrl neg: 5′-*AGCACGTAATGTCCGTGGAT*-3′, MXRA8: 5′-*ACTGCGTATCGAGCCGCTGG*-3. pRRL.sin.cPPT.SFFV-Nanoluc11S/IRES-puroR is a kind gift from J. McKellar (IGMM, CNRS UMR5535, Montpellier, France). In this vector, the Puro resistance was replaced by a Neo resistance to generate pRRL.sin.cPPT.SFFV-Nanoluc11S/IRES-NeoR. Sequence of each plasmid was verified by Sanger sequencing.

### Cell culture

Human cell lines HEK 293T (ATCC CRL-11268) and RPE-1 (ATCC CRL-4000) were obtained from ATCC. HT1080 cells (ATCC-CCL-121) were a gift from N. Arhel’s lab (IRIM, CNRS UMR9004, Montpellier, France), BJ hTert cells (ATCC-CRL-3627) were a gift from J.C. Andrau (IGMM, CNRS UMR5535, Montpellier, France), AB1079 cells were obtained from Myoline Platform (Center of Research in Myology, UM76, INSERM U974, UMR 7215), C2C12 expressing Flotillin-2-GFP cells were reported in (*23*, *24*). HEK 293T, HT1080, BJ and C2C12 cells were cultured in DMEM medium (Gibco BRL) supplemented with 10% fetal bovine serum, 100 U/ml penicillin/streptomycin. RPE-1 cells were cultured in F-12 medium (Gibco BRL) supplemented with 10% fetal bovine serum, 100 U/ml penicillin/streptomycin. AB1079 cells were cultured in DMEM (Gibco BRL) supplemented with 20% fetal bovine serum, 25µg/ml fetuin (Life Technologies, ref 10344026), 0,5ng/ml bFGF (Life Technologies, ref PHG0026), 5µg/ml Insulin (Sigma, ref 91077C-1G), 0,2µg/ml Dexamethasone (Sigma, ref D4902-100mg) and 100 U/ml penicillin/streptomycin. All cell lines were regularly checked for mycoplasma contamination using Lonza MycoAlert^™^ detection kit.

HT1080 cells stably expressing MXRA8-GFP and MXRA8 R97A-GFP were generated by transduction with pRRL.sin.cPPT.SFFV-MXRA8-EGFP/IRES-puroR and pRRL.sin.cPPT.SFFV-MXRA8 R97A-EGFP/IRES-puroR containing-vectors, respectively. C2C12 cells stably expressing Flotillin-2-GFP were generated by transduction with pBabe-Flotillin-2-GFP containing vectors. RPE-1 cells stably expressing mCherry or Flotillin-2 mCherry were generated by transduction of pBabe-mCherry or pBabe-mCherry-Flotillin2 containing-vectors. RPE-1 cells stably expressing Nluc-11S were generated by transduction with pRRL.sin.cPPT.SFFV-Nluc11S/IRES-NeoR containing vectors.

RPE-1 cells MXRA8-knockout cells were generated by transduction with pLentiCRISPR-V2-Ctrl or -MXRA8-NeoR containing lentivectors.

HT1080 cells constitutively expressing MXRA8-GFP or MXRA8 R97A-GFP were cultured in DMEM (Gibco BRL) supplemented with 10% fetal calf serum, 100 U/ml penicillin and streptomycin, and 1 µg/ml puromycin at 37°C in 5% CO_2_. RPE-1 cells constitutively expressing TurboID-HA, MXRA8-TurboID-HA, Nanoluc-11S and RPE-1 knockout cells were cultured in F-12 media (Gibco BRL) supplemented with 10% fetal calf serum, 100 U/ml penicillin and streptomycin, and 500 µg/ml Geneticin (Thermofisher Scientific) at 37°C in 5% CO_2_. Cell lines were tested negative for mycoplasma.

### Transfection, transduction and RNA interference

For RNA-mediated interference experiments, cells were transfected using lipofectamine RNAiMax (Thermofisher Scientific) according to the manufacturer’s instructions with 30nM siRNA oligonucleotide duplexes. The sequences of the siRNA duplexes were: for AP-2: 5′-UGCCAUCGUGUGGAAGAUCAA-3′ (Merck), Human Flotillin-1: 5′-GUGGUUAGCUACACUCUGA-3′ (Eurogentec), Human Flotillin-2: 5′- GGUGAAGAUCAUGACGGAG-3′ (Eurogentec), Predesigned MXRA8: 5’- GUGAGGACAUCCAGCUAGA-3’ (SASI_Hs01_00188471, Merck). The scramble siRNA controls used was universal siCTRL1 (SIC001, Merck).

For plasmid transfection experiments, HEK 293T cells were transfected by the calcium phosphate precipitation method. HT1080 and C2C12 cells were transfected with JetPEI (Polyplus) according to manufacturer’s instructions. RPE-1 cells were transfected with Lipofectamine 2000 (Thermofisher Scientific) according to the manufacturer’s instructions. For transduction experiments, lentiviral vector stocks were obtained by transfection of HEK-293T cells in 6-well plates with vectors expressing Gag-Pol, the miniviral genome, and the VSV-Env glycoprotein, at a ratio of 1:1:0.5. The culture medium was changed 6 h post-transfection, and vector-containing supernatants harvested 36 h later, filtered and stored at −80°C. Transduction with lentivectors was performed by incubating cells for 8 h prior to changing media for fresh media. Puromycin or Geneticin selections were performed 24 h post-transduction.

### Viral production and purification

The CHIKV infectious clone LR-OPY1 (CHIKV-Luc) was a kind gift from Andres Merits. The MAYV-Luc and SINV-GFP infectious clones were generously provided by James Wegger-Lucarelli (Virginia-Tech, Blacksburg, VA, USA) and Enzo Poirier (Institut Curie, Paris, France) and have been described elsewhere (*51*). Each infectious clone was transcribed *in vitro* from the SP6 promoter using the mMESSAGE mMACHINE kit (Ambion) according to the manufacturer’s instructions. RNA (0.5 µg) was then electroporated into 5×10^6^ BHK-21 cells with two pulses at 1.5 kV, 25 µF and ∞Ω. After two days, the cell culture supernatant was harvested, filtered through 0.22 µm filters, aliquoted and stored at −80°C.

The CMV-Car2-CHIKV-2SG-Nanoluc molecular clone was a kind gift from Andres Merits. HEK 293T cells were transfected using the calcium phosphate method. 48 hours post-transfection, the supernatant from the HEK 293T cells was incubated on BHK-21 cells. After two days, the BHK-21 supernatant was harvested, filtered through 0.45 µm filters, aliquoted and stored at −80°C. Viral stocks were titered using Vero cell plaque assays.

For CHIKV-LPs production, subconfluent HEK 293T cells in 10cm dishes were transfected with pCAGs-C-Env, pCAGs-C-Env-Ruby3 or pCAGs-C-Env- peptide 86 plasmids by the calcium phosphate precipitation method. The medium was changed 6 hours post-transfection, and the supernatant was collected 72 hours post-transfection. This supernatant was clarified by low-speed centrifugation for 10 minutes, filtered through a 0.22µm membrane filter and pelleted through a 20% sucrose cushion in HNE buffer (20mM Hepes, 150mM NaCl, 0.1mM EDTA, pH 7.4) at 120,000g for 2 hours at 4°C using a Beckman SW32-Ti rotor. The pellet was gently resuspended in HNE buffer and stored at 4°C until use.

For density gradient analysis, pseudoparticles were produced as described above and pellets were gently resuspended in Optiprep C buffer (100 mM NaCl, 0.5 mM EDTA, 50 mM Tris-HCl, pH 7.4). The pellets were then subjected to a continuous iodixanol gradient (5%–30%) prepared the previous day in Optiprep B buffer (300 mM Tris-HCl, 0.5 mM EDTA, pH 7.4) and left overnight at 4°C. Ultracentrifugation was performed at 160,000g for 2 h at 4°C with a Beckman SW41-Ti rotor. 12 fractions of 1 ml were collected from the tubes and analyzed by Western blotting with a mouse envelope E1 antibody, as described previously.

The concentration of pseudoparticles was characterized by fluorescence-based nanoparticle tracking analysis (NTA) using a ZetaSizer Twin 230 (Particle Metrix) equipped with 488-nm excitation and 500-nm emission filter. Samples were diluted 1000-fold in PBS before injection, and measurements were done at 25°C, at 30 frame/s. Data were processed with ZetaNavigator 1.4.

### Infection

Cells were infected with either CMV-Car2-CHIKV-2SG-Nanoluc, CHIKV-Luc, MAYV-Luc or SINV-GFP at a given MOI. At 24 h post-infection, cells were lysed in Passive Lysis Buffer (Promega) and Nanoluciferase activity was measured with the Genofax-C system (Yelen), and luminescence was detected using a plate reader (Infinite^®^ 200 PRO, Tecan).

For CHIKV-LPs- peptide 86 entry assays, RPE-1 cells constitutively expressing Nanoluc-11S were seeded at 2.5 x 10^4^ per well in 96-well plates in triplicate in two plates and cultured overnight. The next day, CHIKV-LPs-peptide 86 were diluted in fresh F-12 medium and added to cells, either at 4°C or at 37°C. To assess CHIKV-LPs-peptide 86 entry, Nano-Glo® Live Cell Reagent (Promega) was added to the plate at 37°C according to the manufacturer’s instructions, and Nluc activity was monitored from 0 min onwards. To assess total CHIKV-LPs-peptide 86 binding to cells, cells were incubated with CHIKV-LPs-peptide 86 for 1 h at 4°C and subsequently washed twice with ice-cold PBS. Cells were then lysed and Nluc activity was measured using the Nano-Glo® Lytic Detection System (Promega) according to the manufacturer’s instructions. Luminescence was normalized to total cellular protein content determined by Bradford assay.

### BioID and Mass Spectrometry

RPE-1-TurboID-HA and RPE-1-Mxra8-TurboID-HA cells were seeded at 4 × 10^6^ cells per 10-cm dish and induced overnight with 1 µM doxycycline. On the day of the experiment, cells were incubated for 30 min at 37°C with 250 µM biotin. Cells were then washed five times with ice-cold PBS and lysed in RIPA buffer supplemented with protease inhibitors and 1 mM PMSF. Following centrifugation (3,400 × g, 10 min, 4°C), approximately 3 mg of total protein was incubated with 100 µL pre-washed streptavidin magnetic beads for 1 h at 4°C with rotation. Beads were then sequentially washed with RIPA buffer, 1 M KCl, 0.1 M Na₂CO₃ and 2 M urea diluted in 10 mM Tris-HCl (pH 8.0), followed by two washes with RIPA buffer. Bound proteins were eluted in 3× sample buffer containing 2 mM biotin and 20 mM DTT after boiling at 95°C for 10 min. Eluates were analysed by mass spectrometry and immunoblotting. Input and flow-through fractions were retained for western blot analysis.

Proteins were separated by SDS-PAGE gel using a short (2 cm) migration. Single pieces of gel were excised for each sample, and proteins were in-gel digested using Trypsin (Gold, Promega), as previously described(*52*).

Mass spectrometry experiments were performed on a nano-flow HPLC (RSLC U3000, ThermoFisher Scientific) coupled to a Q Exactive HF-X mass spectrometer equipped with a nanoelectrospray source (ThermoFisher Scientific). Peptide samples were solubilized in 0.05% trifluoracetic acid (TFA) / 2% acetonitrile (ACN), and were injected for desalting and pre-concentration on a PepMap®100 C18 precolumn (0.3 mm x 5 mm; ThermoFisher Scientific). Peptides separation was done on a 25 cm analytical reversed-phase column (75 µm inner diameter, Acclaim Pepmap 100® C18, Thermo Fisher Scientific) using a 60 min gradient of 6 to 40% of buffer B (80% ACN, 0.1% formic acid) and a flow rate of 300 nL/min. Mass spectra were acquired using Xcalibur v4.7 (Thermo Fisher Scientific). MS analyses were performed in data-dependant mode (DDA). Full scans (350-1500 m/z) were acquired in the Orbitrap mass analyser with a 120000 resolution at 200 m/z. For the full scans, 3 x 10^6^ ions were accumulated within a maximum injection time of 60 ms. The twelve most intense ions with charges >= 2 were sequentially isolated to target value of 1 x 10^5^ with a maximum injection time of 50 ms and fragmented by HCD in the collision cell (normalized energy of 28%) and detected in the Orbitrap analyzer at 30000 resolution.

Raw data were processed using MaxQuant (v2.0.3.0)(*53*) and Andromeda for database search with label-free quantification (LFQ), match between runs and the iBAQ algorithm enabled(*54*). The MS/MS spectra were matched against the UniProt Reference proteome of Homo sapiens (Proteome ID UP000005640) (release 2025_04; https://www.uniprot.org/), supplemented with a custom contaminants database. Default search parameters were applied. Oxidation (Met) and Acetylation (N-term) were used as variable modifications and Carbamidomethylation (Cys) was used as fixed modification. FDR was set to 1% for peptides and proteins. A representative ID in each group was automatically selected using an in-house bioinformatics tool (Leading v3.5). Graphical representation and statistical analysis of MS/MS data were performed using Perseus (v1.6.15.0)(*55*).

### Western-blot analysis

Cells were washed with PBS and lysed in 1X sample buffer (30 mM Tris–HCl pH 6.8, 1% SDS, 5% Glycerol, 2.5% β-Mercaptoethanol, and 0.02% bromophenol blue). Cell lysates were then resolved by SDS-PAGE and analyzed by immunoblotting using primary and secondary antibodies as described before. Immunoblots were revealed by fluorescence or chemiluminescence using the Clarity ECL Western Blotting Substrate (Bio-Rad) and a ChemiDoc gel imaging system (Bio-Rad).

### Flow cytometry

Live cells were stained at 4°C for cell surface expression analysis. Immunolabeling was performed by a 30 minutes incubation of antibodies against MXRA8 (MBL, 1:1000) diluted in DMEM (Gibco BRL) supplemented with 10% fetal bovine serum, 100 U/ml penicillin/streptomycin, followed by a mouse secondary antibody (Alexa-647, Invitrogen) diluted in PBS and 0.2% BSA. Cells were then washed twice with cold PBS and detached with pre-warmed 0.25 mM EDTA solution, collected and centrifuged at 500×*g* for 5 min at 4°C and run on a NovoCyte (ACEA Biosciences) flow cytometer equipped with 488- and 640-nm lasers. Data analysis was performed using Novocyte software (ACEA Biosciences).

### MXRA8 and transferrin uptake assays

Loss of surface assays to monitor MXRA8 or transferrin (Tf) uptake by flow cytometry were performed by seeding RPE-1 cells at 1 x 10^5^ cells per well in 12-well plates and cultured overnight at 37 °C. The next day, cells were equilibrated in fresh DMEM medium supplemented with 25 mM HEPES (DMEM-Hepes) for 30 min at 37 °C, transferred on ice. Primary antibodies against MXRA8 or Tf-Biotin were bound on ice for 30 min in ice-cold DMEM-Hepes. Endocytosis was performed at 37 °C in warm DMEM-Hepes for 2, 5, 10, 20, or 40 min and stopped on ice with ice-cold PBS and 0.2 % BSA. Secondary antibodies (for MXRA8 labelling) or Streptavidin-647 (for Tf-Biotin labelling) were bound on ice for 30 min and cells were analysed by flow cytometry as described before.

Continuous uptake assays to monitor MXRA8 or Tf uptake by confocal microscopy were performed by seeding RPE-1 cells at 7 × 10⁴ cells on glass coverslips in 24-well plates and cultured overnight at 37 °C. The next day, cells were equilibrated in fresh DMEM-Hepes medium for 30 min at 37 °C and incubated with primary antibody against Mxra8 (MBL, 1:500) or Tf-Biotin (Sigma, 10 µg/ml) diluted in DMEM-Hepes for 10 min at 37 °C. Following uptake, cells were transferred on ice, washed three times with ice-cold PBS, and stripped with three 30 sec ice-cold acid washes (300 mM NaCl, 5 mM KCl, 1 mM CaCl₂, 1 mM MgCl₂, 0.2 M acetic acid, pH 2.5) to remove extracellular cell surface antibodies. Cell membrane labelling was performed with WGA-A488 (5 µg/ml) for 10 min on ice. Cells were then fixed with 4 % PFA for 10 min, permeabilized with PBS, 1% BSA and 0.1% Saponin for 2 min and labelled with secondary antibody against MXRA8 or Streptavidin-647 (1:500) in PBS, BSA 1 % for 40 min at room temperature. Samples were then mounted with Mowiol mounting medium. Images were acquired on a Zeiss LSM980 8Y Airyscan confocal microscope (MRI facility, Montpellier). Image analysis was performed with Image J/Fiji. Cell segmentation and quantification of mean intensities of > 50 cells per assay was performed with Cell Profiler.

For co-uptake assays, RPE-1 cells were seeded at 7 × 10⁴ cells per 13 mm #1.5 coverslip and cultured for 24 h. One hour prior to the uptake assay, cells were refed with fresh medium. Cells were then incubated with 2 μg/ml anti-MXRA8 antibody and 25 μg/ml biotinylated transferrin (Tf-biotin) and 25 μg/ml TRITC transferrin (Tf-TRITC) in complete medium for the indicated time course. Following uptake, cells were washed twice in PBS and subjected to three sequential 30 s acid washes (300mMNaCl, 5mMKCl, 1mM CaCl_2_, 1mM MgCl_2_, pH2.5) to remove residual surface-bound ligand, before fixation in 3.2% paraformaldehyde (PFA) in PBS. Samples were imaged on a Zeiss Axio Imager Z2 widefield microscope equipped with a 100×Plan-Apochromat 1.46 NA oil-immersion objective and an Andor Zyla 4.2 sCMOS camera. Images were background-corrected by subtraction of a 50-pixel median-filtered image, and Pearson’s correlation coefficient (r) was calculated in Fiji.

### Light microscopy

For immunofluorescent studies, cells were fixed with 3.2% paraformaldehyde (PFA) for 10 min at room temperature, washed with PBS, incubated with PBS and 0.1 M NH_4_Cl for 5 min, permeabilized with 0.1% Triton X-100 for 3 min, and blocked with PBS and 1% BSA for 20 min. Immunolabeling was performed by a 45-minute incubation with primary antibodies diluted in PBS and 1% BSA, followed by a 45-minute incubation with the secondary antibody diluted in PBS and 1% BSA. Cells were then mounted with Mowiol mounting medium. Fixed samples were imaged on a Zeiss LSM980 8Y Airyscan confocal microscope (MRI facility, Montpellier). Image analysis was performed with Image J/Fiji.

TIRF microscopy studies on fixed cells were performed by seeding RPE-1 cells at 7 × 10⁴ cells per 13 mm #1.5 coverslip and cultured for 24 h before transfection with MXRA8-Halo, FLOT2-GFP, or clathrin light chain-mCherry using Lipofectamine 2000 (Invitrogen). Surface Halo-tagged MXRA8 was labelled by incubation with Janelia Fluor® 646 HaloTag® Ligand (Promega) for 20 min, after which cells were fixed in 3.2% PFA/PBS and immunostained with antibodies against AP-2 and TfR or imaged live for co-transfection experiments. Imaging was performed on a Nikon inverted total internal reflection fluorescence (TIRF) microscope fitted with a 100× Plan-Apochromat TIRF 1.49 NA oil-immersion objective and an Andor iXon Ultra 897 EMCCD camera, with an evanescent field penetration depth of ∼100 nm. Images were background-corrected by 50-pixel median-filter subtraction, and Pearson’s correlation coefficient (r) was calculated in Fiji.

Live-cell TIRF microscopy and confocal spinning disk microscopy were performed by seeding RPE-1 cells at 1.5 × 10⁵ cells into FluoroDish Cell Culture dishes (WPI) and co-transfected with FLOT2-GFP, and MXRA8-Halo using Lipofectamine 2000 (Invitrogen). Surface Halo-tagged MXRA8 was labelled by incubation with Janelia Fluor® 646 HaloTag® Ligand (Promega) for 20 min and then rinsed 3x with culture medium. Live-cell TIRF imaging was performed on a Nikon inverted TIRF microscope equipped with a 100× Plan-Apochromat TIRF 1.49 NA oil-immersion objective and an Andor iXon Ultra 897 EMCCD camera, with an evanescent field penetration depth of ∼100 nm. Frames were acquired at 3 s intervals over a total of 10 min. Images were background-corrected by 50-pixel median-filter subtraction using Fiji prior to analysis.

Live-cell confocal spinning disk imaging was performed on an Olympus SR spinning disk confocal microscope (objective 100× UPLXAPO, 1.42 NA) equipped with a sCMOS Fusion BT Hamamatsu camera controlled by the CellSens software. Briefly, fluorescent CHIKV-LPs were added for 20 min at 37°C before acquisition. Then, stacks of 8 planes were acquired from the top of the cell (z-step : 400 nm ; time interval between 2 stacks : 15,891sec). Acquired images were submitted to background correction (rolling ball radius 50 pixels) and bleach correction (Histogram matching) using Fiji. The mean intensity for each channel was measured within the area outlined by the dotted circle shown on the images corresponding to the top plane of each stack.

### Transmission Electron Microscopy

Characterization of CHIKV-LPs by Transmission Electron Microscopy (TEM) was performed by infecting HEK 293T cells at MOI=2 or transfected with 3µg plasmid pCAGs-C-Env or pCAGs-C-Env-Ruby3 in a 6-well plate using JetPEI (Polyplus) according to the manufacturer’s instructions. At 24h post-infection and 48h post-transfection, cells were fixed with 2.5% (v/v) glutaraldehyde in PHEM buffer and post-fixed in 1% osmium tetroxide and 0.8% K4Fe(CN)6 for 1h at room temperature. Samples were then dehydrated in successive ethanol baths (50/70/90/100%) and infiltrated with propylene oxide/EMbed812 mixtures prior to embedding. 70 nm ultrathin cuts were made on a PTXL ultramicrotome (RMC, France), stained with uranyl acetate/lead citrate and observed on a Tecnai G2 F20 (200 kV, FEG) TEM at the Electron Microscopy Facility COMET, INM, Montpellier.

### CLEM experiments

C2C12 cells stably expressing FLOT2-GFP were grown on alpha-numerically gridded coverslips (Ibidi, France). Unroofing of cells was performed by tip sonication as reported in (*56*). Briefly, cells were rinsed in cold Ringer buffer supplemented with Ca^2+^ (155mM NaCl, 3 mM KCl, 3mM NaH_2_PO_4_, 5mM HEPES, 10mM glucose, 2 mM CaCl_2_, 1mM MgCl2, pH 7.2), then immersed 30 s in Ca^2+^-free Ringer 0.5 mg·mL^-1^ poly-L-lysine solution. Cells were unroofed by scanning the coverslip with the tip sonicator at 10% of power under HKMgE buffer (70 mM KCl, 30mM HEPES, 5 mM MgCl2, 3mM EGTA, pH 7.2). Unroofed cells were then fixed in 2% glutaraldehyde HKMgE buffer and stained with phalloidin AlexaFluor 647N for 30 min. After that samples were kept in HKMgE during light microscopy imaging. Images were acquired on a Zeiss LSM980 8Y Airyscan confocal microscope (MRI facility, Montpellier). Excitation sources used were an Argon laser for 488 nm and a Helium/Neon laser for 633 nm. Acquisitions were performed on a 40x/1.4 objective. Multidimensional acquisitions were acquired via an Airyscan detector (32-channel GaAsP photomultiplier tube (PMT) array detector). After light microscopy images, samples were fixed and kept in a 2% glutaraldehyde and 2% paraformaldehyde HKMgE buffer overnight. After that, were treated sequentially with 0.5% Osmium tetroxide OsO4, 1.5% tannic acid and 1% uranyl acetate before being dehydrated with ethanol and HMDS (LFG Distribution, France). Dried samples were then rotary shadowed with 2 nm of platinum and 4-6 nm of carbon using the ACE600 (Leica Microsystems, Germany). Areas of interest from the resulting platinum replicas were separated from the gridded coverslips with 5% hydrofluoric acid and deposited on carbon-coated EM grids (200 mesh formvar/carbon, LFG Distribution, France). Images were processed in Adobe Photoshop to adjust brightness and contrast, and unroofed cells are presented in inverted contrast. Airyscan and electron microscopy images were overlaid using Adobe Photoshop software.

### Correlative Light and Atomic Force Microscopy Imaging

AFM imaging was performed on a NanoWizard 4 atomic force microscope (JPK BioAFM, Bruker Nano GmbH, Berlin, Germany) mounted on an inverted microscope (Nikon Ti-U, Nikon Instruments Europe B.V, Amsterdam, the Netherlands) equipped with a STEDYCON confocal microscope (Abberior Instruments GmbH, Germany). Confocal imaging (λexc. 561 nm, 10%) was performed with a 100X objective (Nikon CFI Plan Apo NA1.45, oil immersion). A software module (DirectOverlay, JPK Bio-AFM, Bruker Nano GmbH, Berlin, Germany) was used to calibrate the tip position with the optical image. Before each set of acquisitions, the sensitivity and spring constant of the cantilever were calibrated (non-contact, thermal noise method). For CHIKV-LP imaging, glass-bottom FluoroDish Cell Culture dishes (WPI) were coated with 0.1% poly-l-lysine (Sigma) overnight at 4°C and rinsed three times with 1 mL of PBS (Thermo Fisher Scientific). C-Env-Ruby3 particles were diluted 10 times in 100µL imaging buffer (10 mM Tris Acetate pH 7.2, 150 mM NaCl) and were deposited for 2 hours at 4°C on the coated dishes for adsorption. Dishes were next filled with 1 mL measurement buffer. AFM topographic images were obtained using the quantitative imaging (QI) mode with MLCT-A cantilevers (nominal spring constant k = 0.05 N/m, Bruker). The applied force was kept in a 300-400 pN range with a constant approach/retract speed of 11 µm/s or 50 µm/s (z-range of 150 nm).

For AFM imaging of unroofed cells, C2C12 cells stably expressing FLOT2-GFP were seeded on glass-bottom FluoroDish Cell Culture dishes (WPI) and transfected with MXRA8-Halo with JetPrime Ultra (Polyplus) according to the manufacturer’s instructions. 24h post-transfection, cells were stained with Janelia Fluor® 646 HaloTag® Ligand (Promega, HT1060) for 15 min, rinsed in PBS and fixed in 3.2% PFA/PBS for 10 min, finally cells were rinsed and kept under PBS during AFM imaging. AFM topographic images were acquired in QI mode with qp-BioAC CB1 cantilevers (spring constant k = 0.2 N/m, Nanosensors). The applied force was kept in a 300-400 pN range.

For live-cell imaging during CHIKV-LP binding, HT1080 cells stably expressing MXRA8-GFP or MXRA8 R97A-GFP were seeded on glass-bottom FluoroDish Cell Culture dishes (WPI). Cell culture dishes were then mounted under the AFM setup and CHIKV-LP-functionalized cantilevers were brought into contact with the cell surface using the JPK software while simultaneously operating a dual-color imaging with the STEDYCON confocal microscope (100x objective, excitation lasers 488 nm and 561 nm, z scan = 0.4 μm, z stack = 3, frame interval = 6 s).

Using the JPK SPM-data processing software, images were flattened with a polynomial/histogram line fit. Low-pass Gaussian and/or median filtering was applied to remove minor noise from the images. Particle height analysis, based on the height (measured) channel in QI mode, was performed using the analysis software’s cross-section tool to calculate the maximal central height of each particle.

### Dynamic Force Spectroscopy (DFS) AFM experiments

AFM DFS measurements were performed on the same NanoWizard 4 described above. Before each set of acquisitions, the sensitivity and spring constant of the cantilever were calibrated (non-contact, thermal noise method (*57*)).

Experiments were performed on parental HT1080 cells and HT1080 cells stably expressing MXRA8-GFP seeded on glass-bottom FluoroDish Cell Culture dishes (WPI). CHIKV-LP functionalized MLCT-BIO cantilevers (nominal spring constant k = 0.05 N/m, Bruker) were used to image 5 × 5 μm areas in quantitative imaging (QI) mode. The AFM tip was oscillated with an amplitude of 800 nm and a frequency of ∼ 0.25 kHz and recording a 128 × 128-pixel resolution image, while the maximum force applied was < 500 pN. The sample was scanned at a 0.125 Hz frequency.

Analysis of rupture forces and linkage stiffness versus retraction speed were obtained from DFS AFM experiments. Briefly, force versus distance (FvD) curves obtained in QI mode were converted into a force–separation curves from which the rupture force, rupture distance and effective spring constant of the tip–cell connection (K_eff_) were extracted with a custom Python script. The cantilever deflection was converted to force (pN) using the calibrated spring constant (kc) and plotted against the vertical tip position (nm), which corrects the piezo height for cantilever bending. Curves were smoothed with a Savitzky–Golay filter to reduce high-frequency noise but preserve the shape and depth of rupture events. The contact point was defined on the retract segment as the first point at which the smoothed force returned to 0 pN and tip–sample separation was calculated relative to this point.

6000 FvD curves were analyzed for each cell type (HT1080 parental cells and HT1080 cells expressing MXRA8-GFP), on average 3000 FvD curves at two tip retraction speeds (11 μm/s and 50 μm/s), acquired on separate cells from independent experiments. For FvD curves that showed an unbinding event, we computed the rupture force, loading rate and the K_eff_. The retraction speed of was calculated from the slope of before rupture of the FvD curves. The measured spring constant K_eff_ describes the mechanical response between the piezo and the cell, which corresponds to the cantilever and the molecular linkage acting as two springs in series:

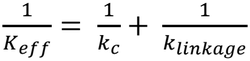

Consequently, the linkage alone was obtained as k_linkage_ = 1/(1/K_eff_ − 1/k_c_). k_c_, the cantilever spring constant, was determined by the thermal tune method before every experiment.

### Data representation and statistical analysis

Data representation was performed using Origin, Prism GraphPad and Spider Python software. Statistical analysis was performed using the two-tailed, unpaired Welch’s t test, or one-way ANOVA multiple comparisons test, with single pooled variance using Prism GraphPad software. In all statistical analysis, the levels of significance were defined as: *P<0.05, **P<0.01, ***P<0.001 and ****P<0.0001.

## ACKNOWLEDGMENTS

The authors acknowledge Aymeric Neyret and Eric Bernard (IRIM, Montpellier) for assistance in TEM imaging and setting up CHIKV infection assays, respectively, and Fabien Blanchet and team members for insightful discussions. The authors also thank Marie Morille and Baptiste Robin (ICGM, Dept. Chimie et Matériaux MacroMoléculaires, Montpellier) for assistance with the Zetaview measurements. We also thank Claire Valotteau (DyNaMo Marseille) for assistance with AFM tip functionalization. The authors acknowledge the imaging facility MRI, a member of the national infrastructure France-BioImaging, supported by the French National Research Agency (ANR-10-INBS-04, «Investments for the future»). Mass spectrometry experiments were carried out using the facilities of the Montpellier Proteomics Platform (PPM, BioCampus Montpellier), a member of the national Proteomics French Infrastructure (ProFI UAR 2048) supported by the French National Research Agency (ANR-24-INBS-0015, Investments for the future F2030). This work has been supported by the ANR (ANR-22-CE11-0027-01) to LP, LB and CGR.

## SUPPLEMENTARY INFORMATION

**Figure S1.**
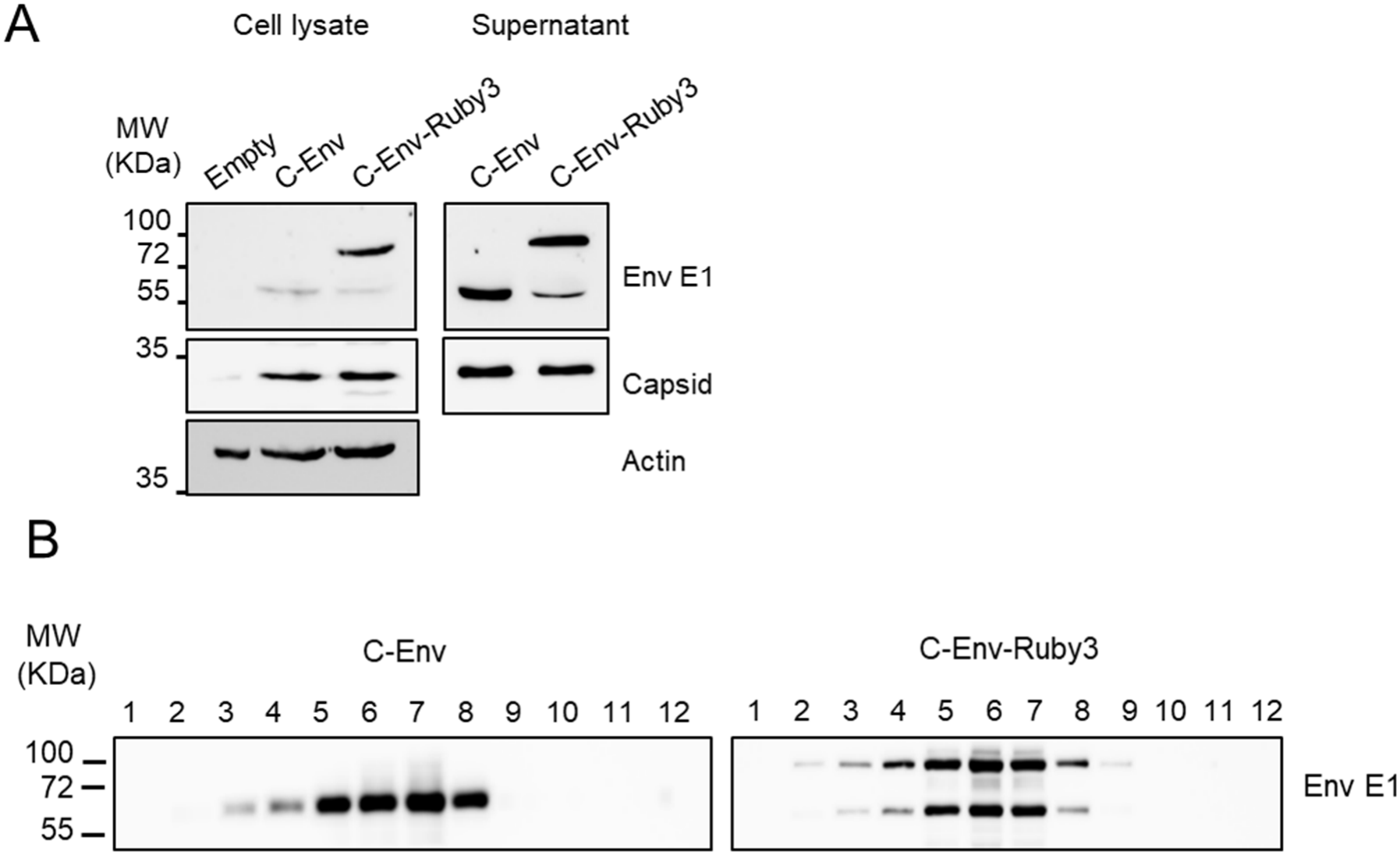
Characterization of C-Env-Ruby3 pseudo-viral particles. A) Western blot analysis of HEK 293T cells transfected with an empty plasmid (pCDNA), C-Env or C-Env-Ruby3. Cell lysates and supernatants were analyzed 72h after transfection of cells with the above plasmids and analyzed with a CHIKV anti-envelope E1 antibody (Env1) and anti-capsid antibody. Actin was blotted as housekeeping gene. B) Western Blot analysis of density gradient purification of the C-Env and C-Env-Ruby3 pseudo-particles. Supernatants of HEK 293T cells at 72h post-transfection were ultracentrifuged on an ioidixanol gradient. 12 fractions of the gradient were analyzed with an anti-envelope E1 antibody (Env1).

**Figure S2.**
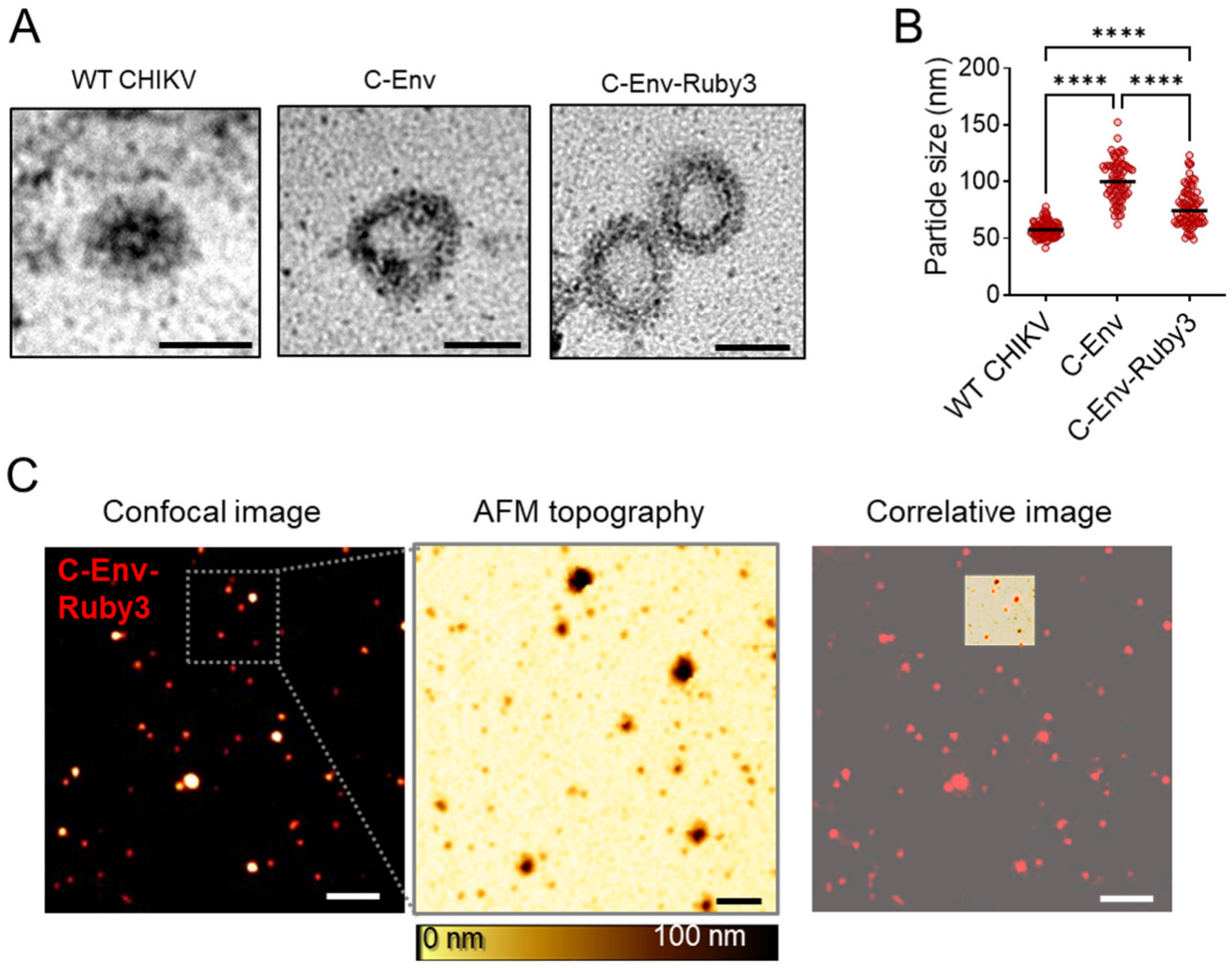
Structural characterization of C-Env-Ruby3 pseudo-viral particles. A) Additional examples of TEM analysis of pseudoparticles obtained from HEK 293T cells infected with WT CHIKV (strain 37997) at MOI = 2 or transfected with C-Env or C-Env-Ruby3. Scale bar, 50 nm. B) Size distribution of WT CHIKV particles (n = 93), C-Env (n = 76) and C-Env-Ruby3 particles (n = 78) was analysed using Image J from TEM images. C) Correlative light and AFM topography (right panel) of C-Env-Ruby3 particles. Confocal image (left panel) of C-Env-Ruby3 particles adsorbed on a poly-l-lysine (PLL)-coated glass were imaged using quantitative imaging (QI) mode AFM (middle panel) in buffer. Scale bar, 2 µm.

**Figure S3.**
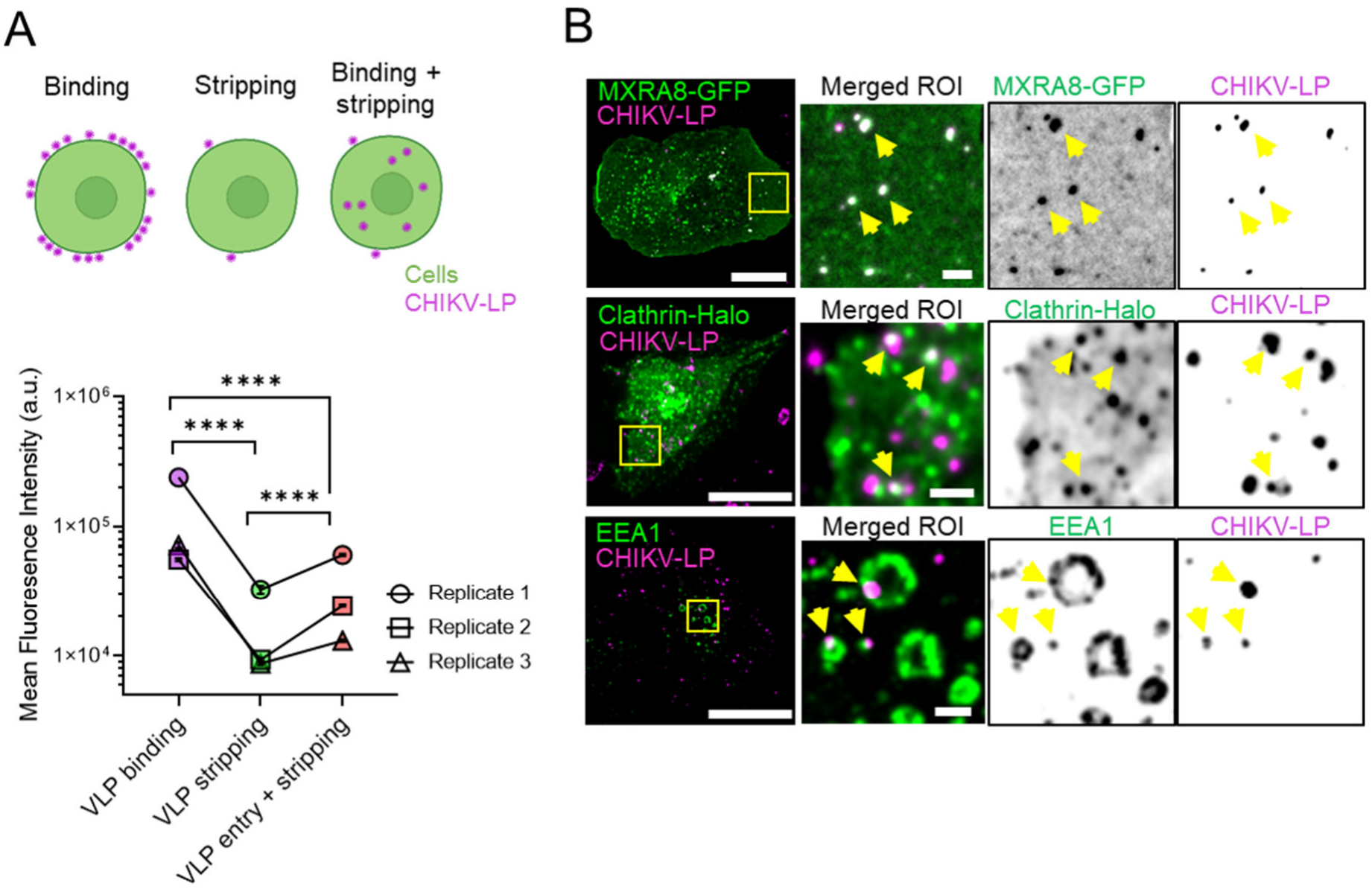
C-Env-Ruby3 particles bind, associate with cellular factors and enter into cells. A) Schematic representation of the flow cytometry assay to monitor the binding and entry of C-Env-Ruby3 particles (magenta) with RPE-1 cells (green). Quantification of the MFI (mean fluorescence intensity, a.u.) of the C-Env-Ruby3 signal by flow cytometry. RPE-1 cells incubated with C-Env-Ruby3 for 1h at 4°C and analyzed by flow cytometry (VLP binding) or treated with pronase for 2 x 5 min (VLP stripping) or incubated for 15 min at 37°C and then treated with pronase (VLP entry + stripping). Each replicate represents n = 10 000 cells analyzed. B) Airyscan/confocal microscopy images showing the co-localization of C-Env-Ruby3 (magenta) with three different cellular markers (green) MXRA8-GFP, Clathrin-Halo tag (JF647) and anti-EE1 antibody on RPE-1 cells that were previously incubated with CHIKV-LPs for 5 min (MXRA8 and Clathrin) or 10 min (EEA1) at 37°C. Yellow arrows highlight regions of overlap. Scale bar, 20µm. Magnified regions (yellow), 2µm.

**Figure S4.**
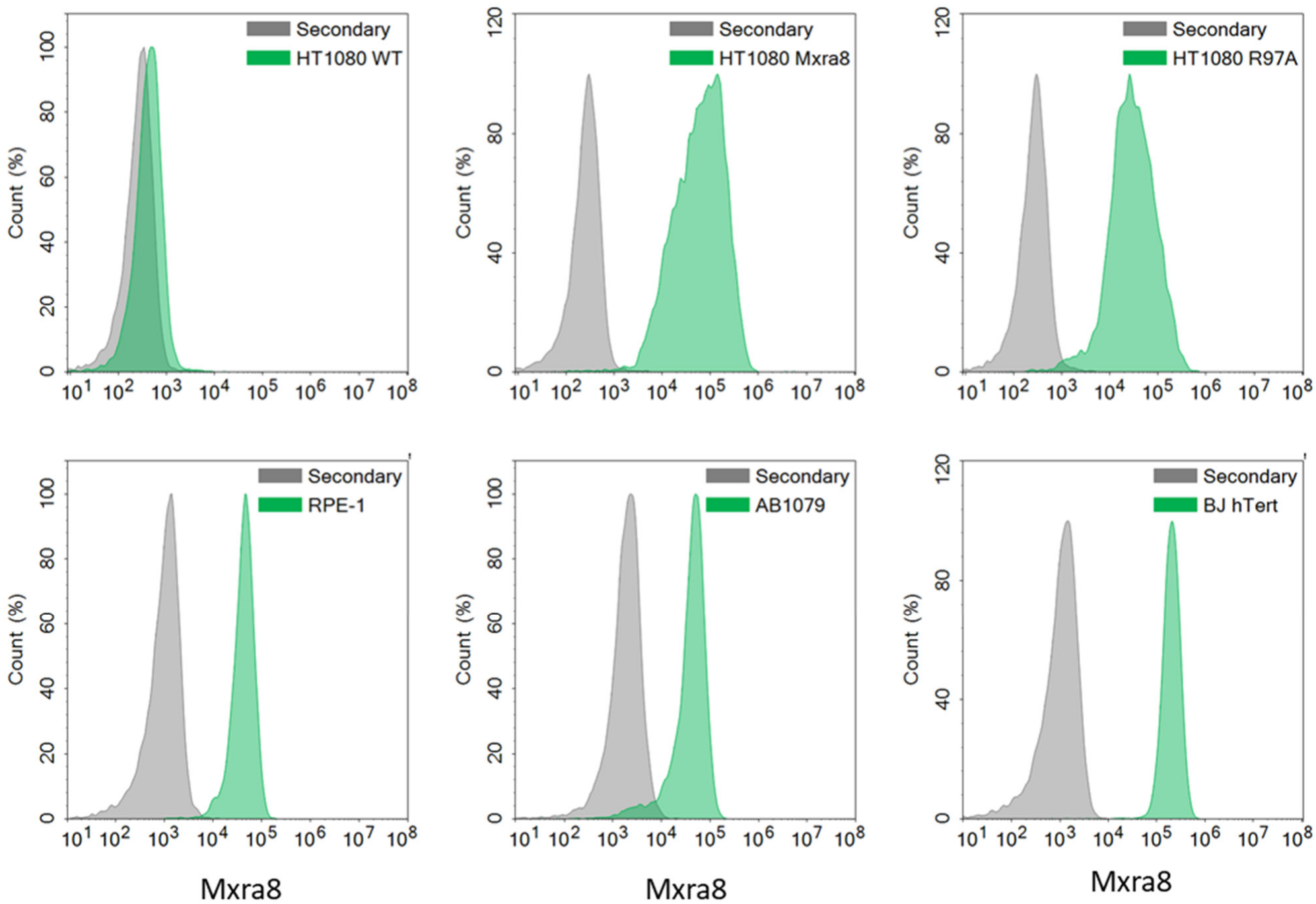
MXRA8 in human cells by flow cytometry. Surface expression of MXRA8 (green) in non-permeabilized cells was detected using an anti-MXRA8 antibody. Representative experiment on HT1080 WT cells, HT1080 cells transduced with MXRA8-GFP or mutant R97A MXRA8-GFP, N-Tert immortalized epithelial RPE-1 cells, immortalized myoblast AB1079 cells, and hTert immortalized fibroblast BJ cells. Number of cells analyzed per experiment, n = 10 000.

**Figure S5.**
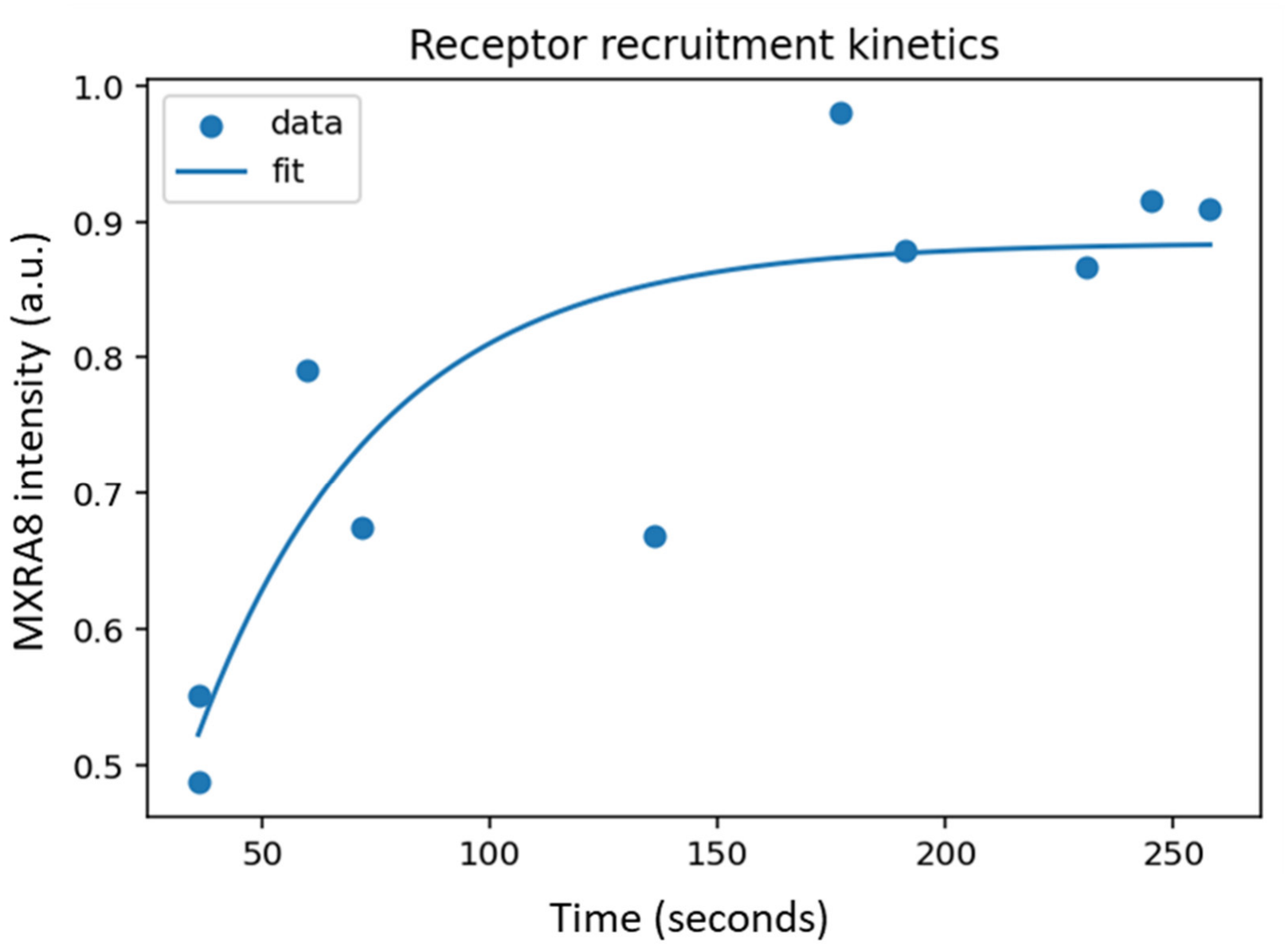
Fitting of the MXRA8 recruitment kinetics. MXRA8 intensity was obtained from CLAFM experiments on HT1080 cells transduced with MXRA8-GFP. Each dot represents an individual experiment from two biological replicates. Fitting (solid line) was performed using a single-exponential function, based on previous reports describing protein recruitment at virus budding sites (*58*): *I*(*t*) = *I*_∞_(1 − *e*^−*k_obs_t*^), where *I*_∞_ is the fluorescence intensity plateau and *k_obs_* reports the apparent rate constant of MXRA8 recruitment at the cell membrane (*k*^2*D*,*eff*^).

**Figure S6.**
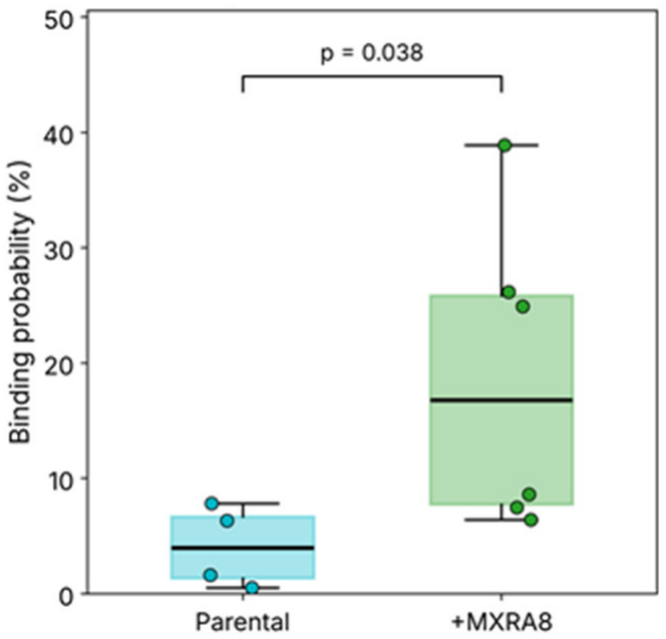
Binding probability from force–distance (FvD) curves obtained by DFS AFM experiments. Box plot representation of the binding probability from force–distance curves performed on HT1080 cells (parental, in cyan) and HT1080 cells expressing MXRA8-GFP (+MXRA8, green). Mann–Whitney t-test is shown in the graph. Error bars are 95% Wilson confidence intervals.

**Figure S7.**
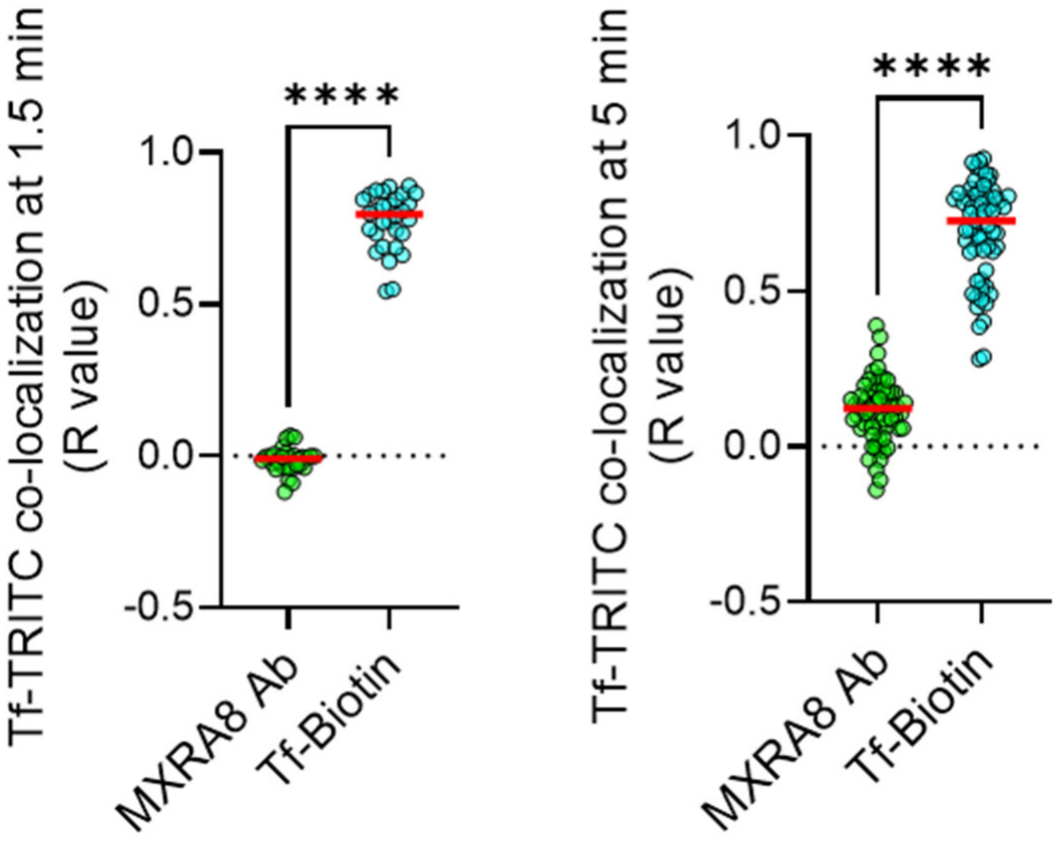
Co-localization of MXRA8 and Transferrin receptor at early time points of endocytosis. Quantifications of the co-localization of transferrin (Tf) Tf-TRITC vs anti-MXRA8 antibody (MXRA8 Ab) (green) and Tf-TRITC vs Tf-Biotin (cyan) after 1.5 and 5 min of continuous co-uptake at 37°C. Co-localisation between channels was quantified by Pearson’s correlation coefficient (R value). Each condition represents n > 100 cells from two independent experiments. Mean, in red. Mann–Whitney test: ****P < 0.0001.

**Figure S8.**
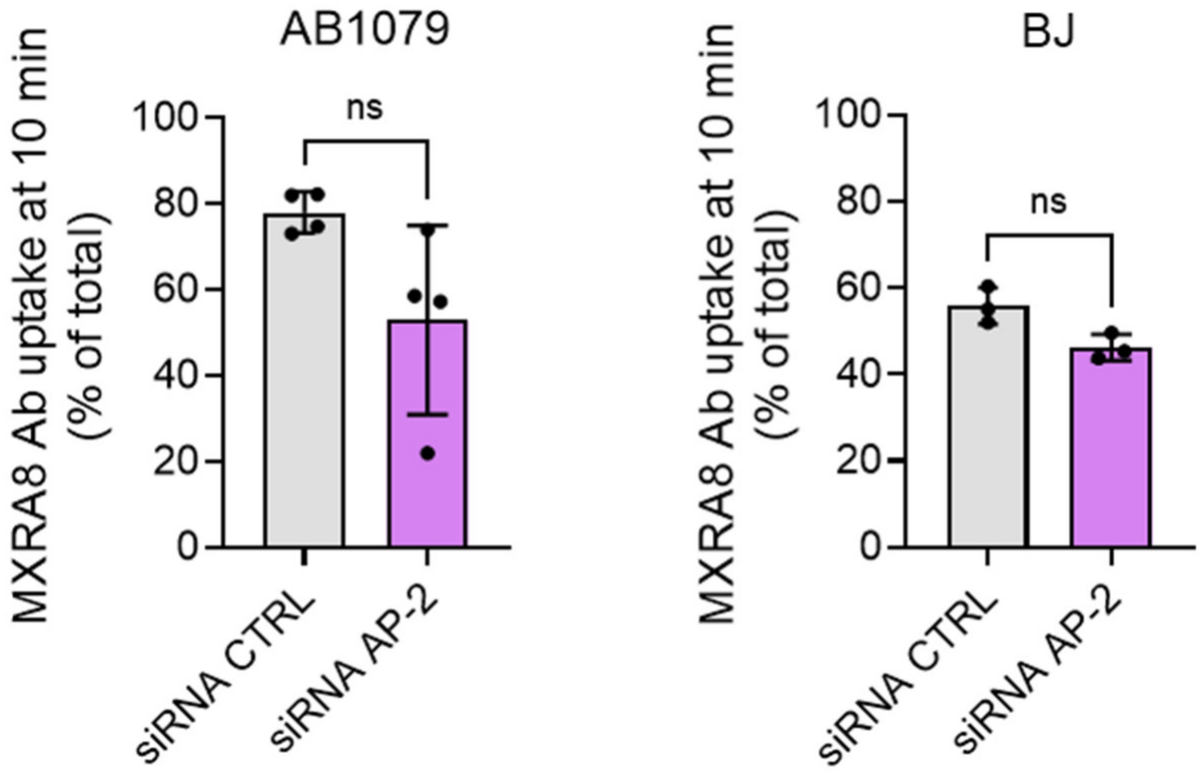
MXRA8 is a clathrin-independent cargo. Measurement of anti-MXRA8 Ab endocytosis in AB1079 and BJ cells by loss-of-surface assay at 10 min by flow cytometry in siRNA CTRL and siRNA AP-2 conditions. Data represent ≥ three biological replicates. Mann–Whitney test: ns P > 0.05.

**Figure S9.**
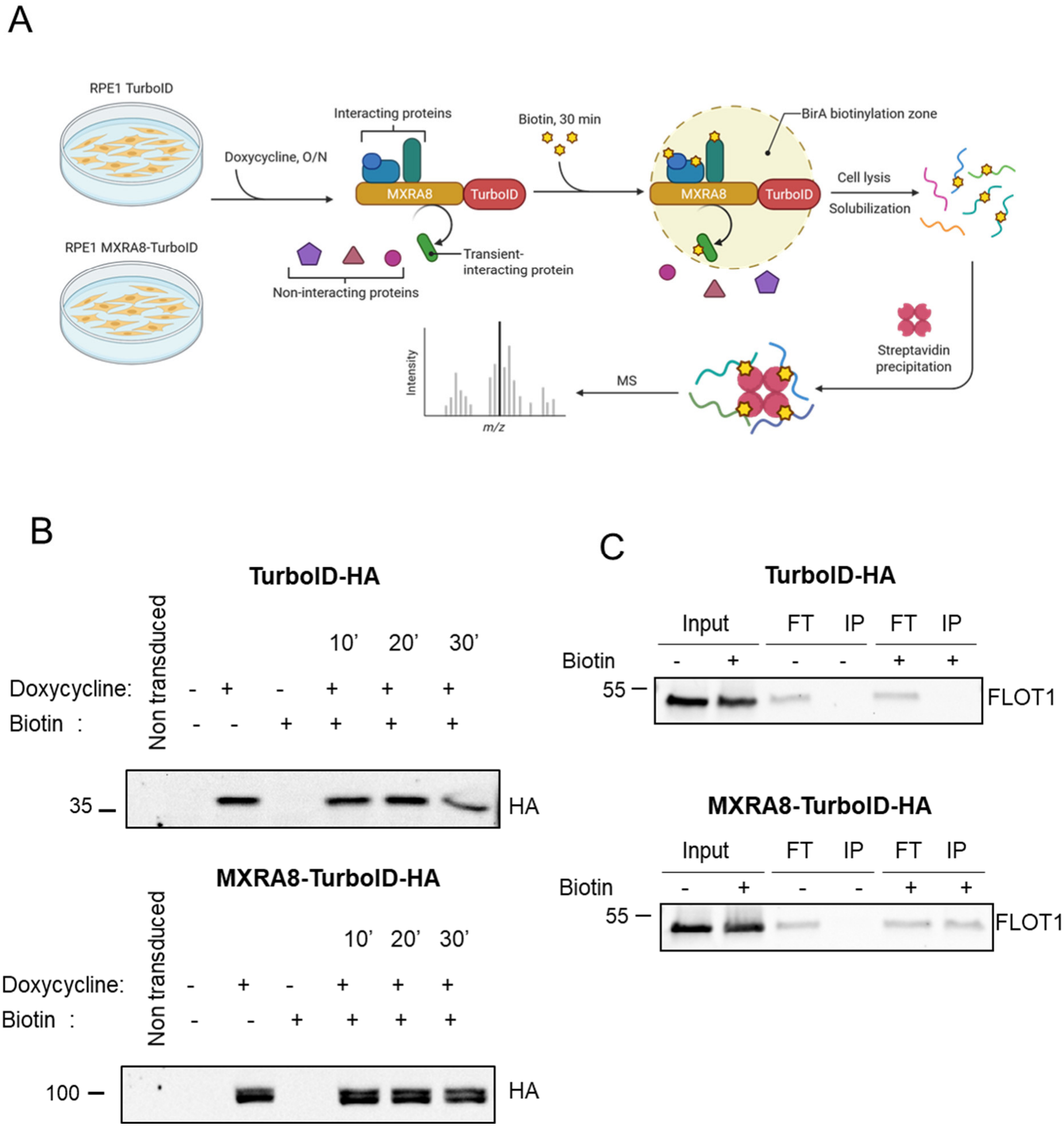
Identification of the MXRA8 proximal proteome by TurboID in RPE-1 cells. A) Schematic representation of the TurboID assay using MXRA8-TurboID as a bait and TurboID as a control to identify, by mass spectrometry, the biotinylated proteins in proximity to the TurboID biotin ligase tag after 30 min incubation with biotin and pulled down through streptavidin-coated beads. B) Western blot analysis showing the expression of TurboID-HA and MXRA8-TurboID-HA in transduced RPE-1 cells after doxycycline induction (1µM, 16 h) and the addition of biotin for 10, 20, and 30 min (250µM), revealed with an anti-HA antibody. C) Western-Blot analysis of a pull-down assay using streptavidin beads in cell lysates (input) from RPE-1 cells transduced with TurboID-HA and MXRA8-TurboID-HA and doxycycline induction (1µM, 16h) after addition of biotin (30 min, 250µM) and revealed with an anti-FLOT1 antibody to show the immunoprecipitated fraction (IP) and flow-through (FT) for each condition.

**Figure S10.**
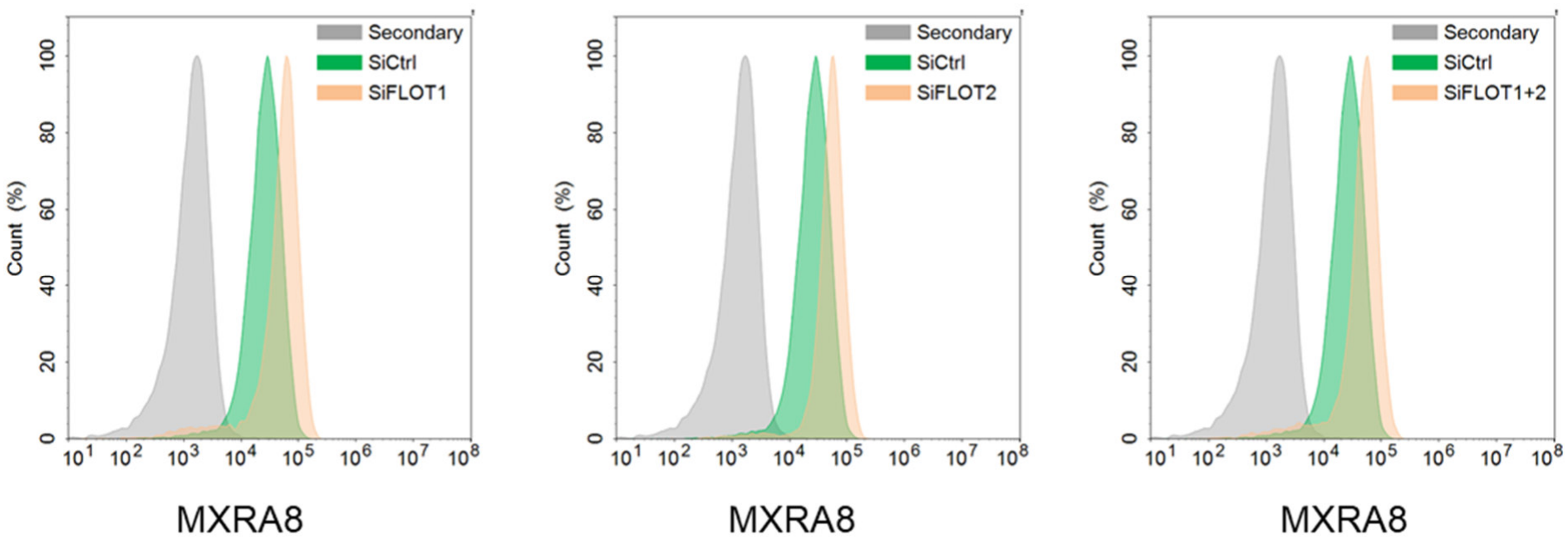
MXRA8 expression in siRNA FLOT1, siRNA FLOT2, and siRNA FLOT1/2. Surface expression of MXRA8 (green) in non-permeabilized cells was detected using an anti-MXRA8 antibody. Representative experiment of RPE-1 cells transfected for 72h with siRNA CTRL, siRNA FLOT1, siRNA FLOT2 and siRNA FLOT1/2 (in yellow). Number of cells analyzed per experiment, n = 10 000.

**Figure S11.**
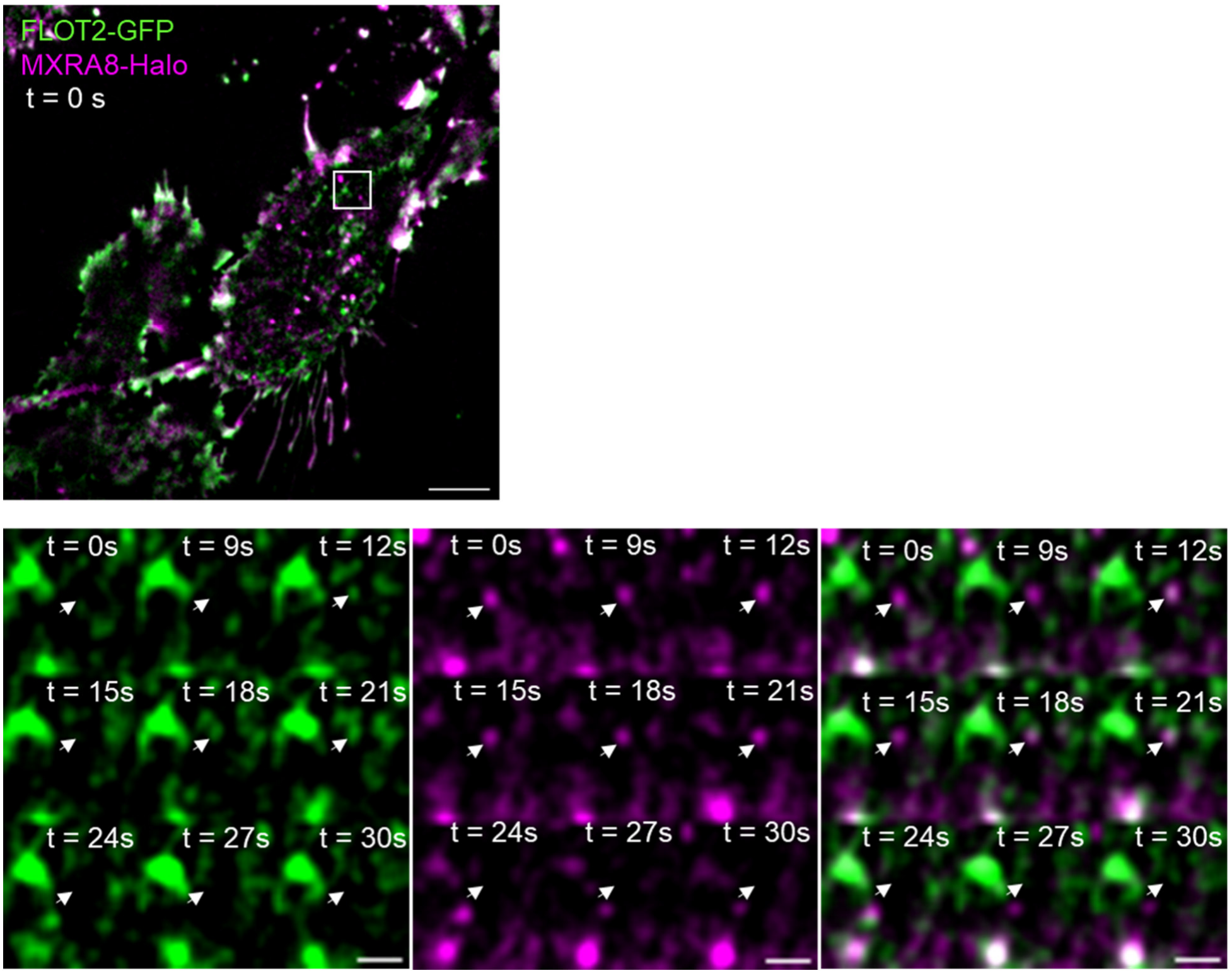
Dynamics of MXRA8-Halo and FLOT2-GFP. Live-cell imaging by TIRF microscopy showing the separated channels of MXRA8-Halo (magenta) and FLOT2-GFP (green) and the corresponding merged image (right panel) at the plasma membrane. Scale bars, 10 μm (overview) and 2 μm (insets).

**Figure S12.**
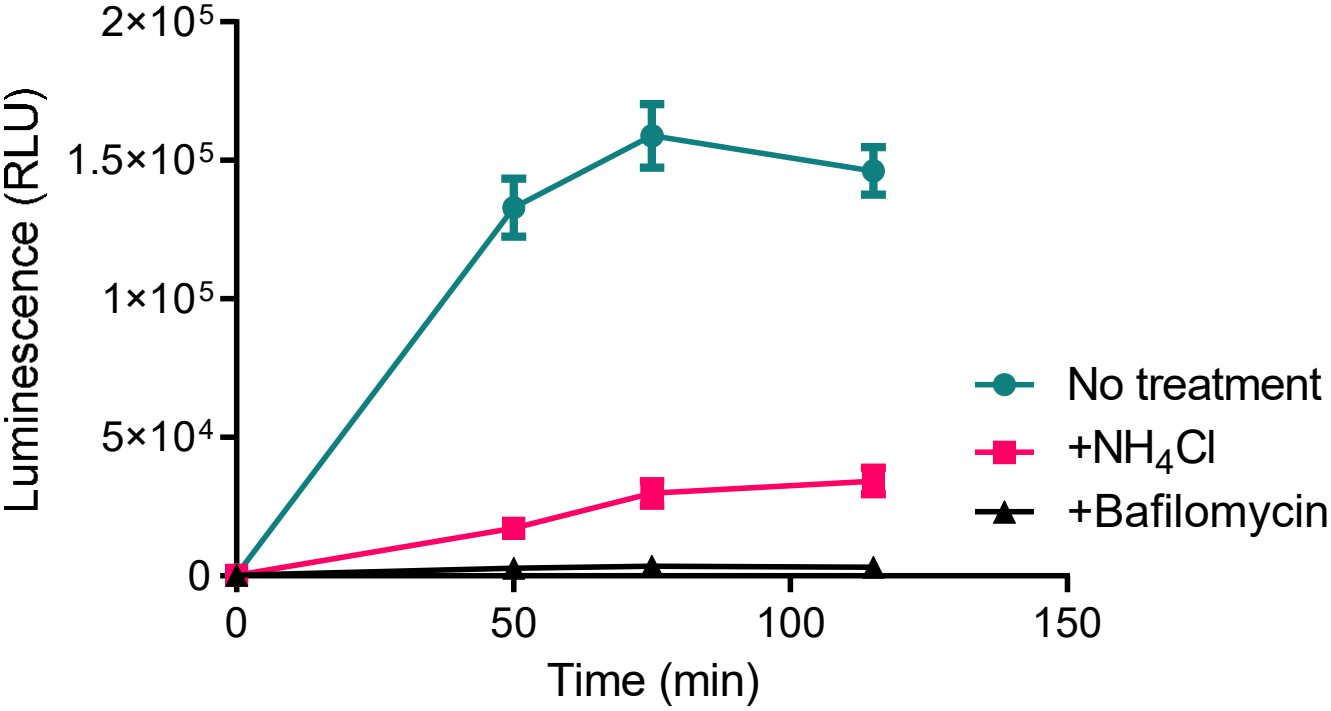
Analysis of CHIKV-LPs internalization at different time points by split Nluc complementation assay. Quantification of CHIKV-LP (C-Env-peptide 86) entry by split Nluc complementation assay at different time points on Nanoluc-11s expressing RPE-1 cells in control (no treatment) and treated NH4Cl (25mM) or bafilomycin A1 (100nM) using the NanoGlo Live Cell reagent (Promega). Each condition was read in luciferase units. Data represent three technical replicates.

**Figure S13.**
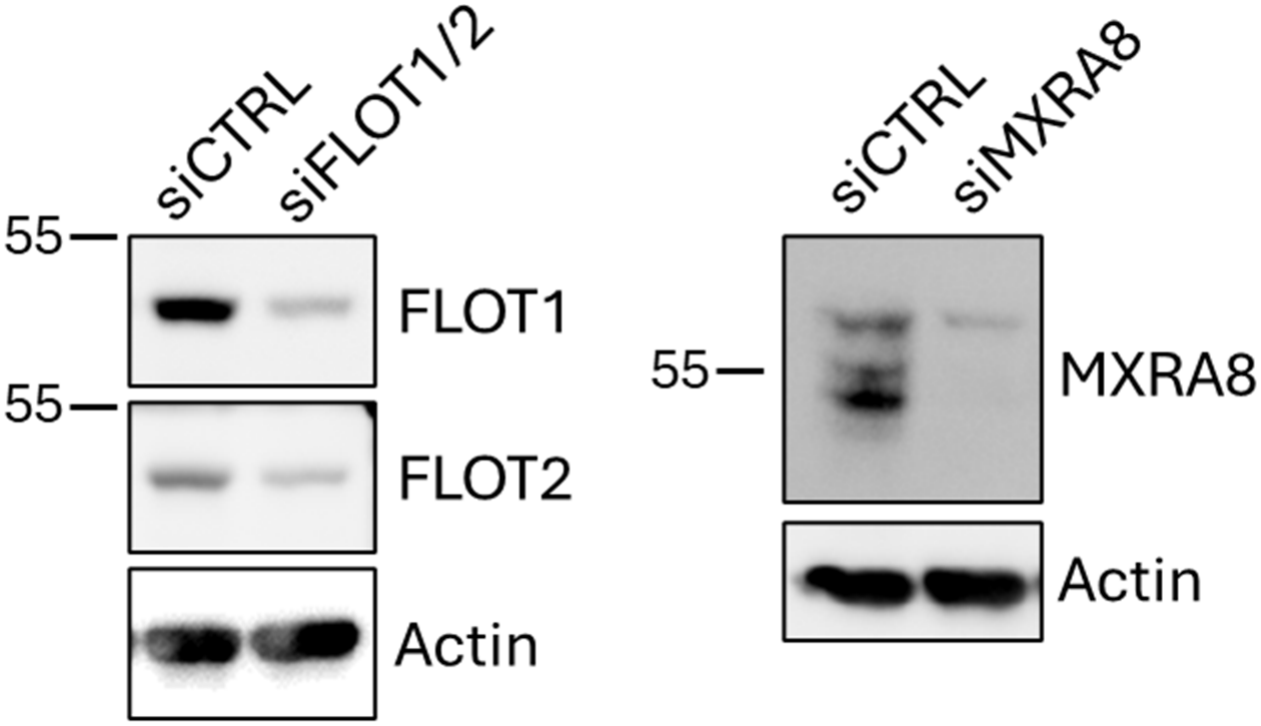
Western blot analysis of 11s-expressing RPE-1 cells treated with siRNA CTRL, siRNA FLOT1/2, and siRNA MXRA8 for 72 h and revealed with anti-FLOT1, anti-FLOT2, and anti-MXRA8 antibodies. Actin was blotted as a housekeeping gene.

**Figure S14.**
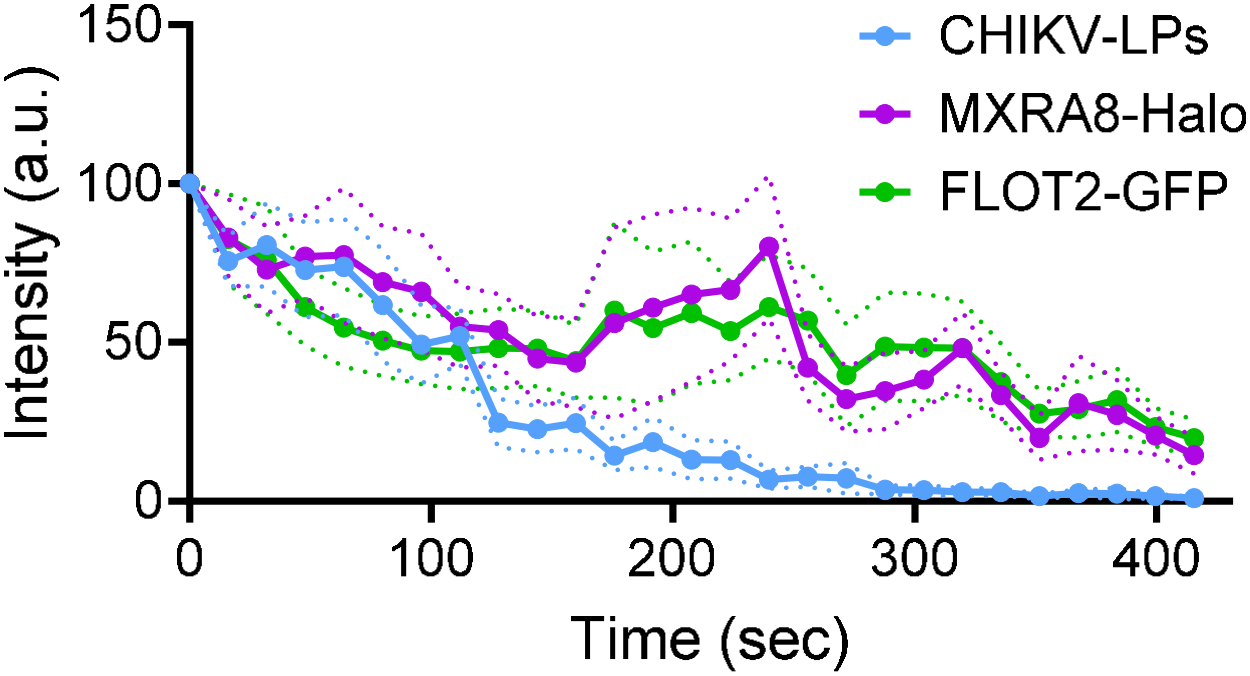
Dynamics of FLOT2-GFP and MXRA8-Halo in CHIKV-LPs. Mean intensity of MXRA8-Halo and FLOT2 signal at CHIKV-LPs at the same z plane for different time points, showing the dynamic MXRA8 and FLOT2 association at CHIKV-LPs.

## REFERENCES

1. W. M. de Souza, M. Lecuit, S. C. Weaver, Chikungunya virus and other emerging arthritogenic alphaviruses. Nat Rev Microbiol 23, 585–601 (2025).

2. V. Kril, O. Aïqui-Reboul-Paviet, L. Briant, A. Amara, New Insights into Chikungunya Virus Infection and Pathogenesis. Annu. Rev. Virol. 8, annurev-virology-091919-102021 (2021).

3. S. C. Weaver, C. Charlier, N. Vasilakis, M. Lecuit, Zika, Chikungunya, and Other Emerging Vector-Borne Viral Diseases. Annu. Rev. Med. 69, 395–408 (2018).

4. O. Zimmerman, A. C. Holmes, N. M. Kafai, L. J. Adams, M. S. Diamond, Entry receptors — the gateway to alphavirus infection. J Clin Invest 133 (2023).

5. A. S. Kim, M. S. Diamond, A molecular understanding of alphavirus entry and antibody protection. Nat Rev Microbiol 21, 396–407 (2023).

6. S. Boulant, M. Stanifer, P.-Y. Lozach, Dynamics of Virus-Receptor Interactions in Virus Binding, Signaling, and Endocytosis. 22 (2015).

7. Y. S. Ooi, K. M. Stiles, C. Y. Liu, G. M. Taylor, M. Kielian, Genome-Wide RNAi Screen Identifies Novel Host Proteins Required for Alphavirus Entry. PLoS Pathog 9, e1003835 (2013).

8. T. E. Hoornweg, M. K. S. van Duijl-Richter, N. V. A. Nuñez, I. C. Albulescu, M. J. van Hemert, J. M. Smit, Dynamics of Chikungunya Virus Cell Entry Unraveled by Single-Virus Tracking in Living Cells. Journal of Virology 90, 4745–4756 (2016).

9. R. L. Ching Hua, K. M. Hussain, J. J. H. Chu, Macropinocytosis dependent entry of Chikungunya virus into human muscle cells. PLOS Neglected Tropical Diseases 13, e0007610 (2019).

10. E. Bernard, M. Solignat, B. Gay, N. Chazal, S. Higgs, C. Devaux, L. Briant, Endocytosis of Chikungunya Virus into Mammalian Cells: Role of Clathrin and Early Endosomal Compartments. PLoS ONE 5, e11479 (2010).

11. A. C. Holmes, K. Basore, D. H. Fremont, M. S. Diamond, A molecular understanding of alphavirus entry. PLoS Pathog 16, e1008876 (2020).

12. R. Zhang, A. S. Kim, J. M. Fox, S. Nair, K. Basore, W. B. Klimstra, R. Rimkunas, R. H. Fong, H. Lin, S. Poddar, J. E. Crowe, B. J. Doranz, D. H. Fremont, M. S. Diamond, Mxra8 is a receptor for multiple arthritogenic alphaviruses. Nature 557, 570–574 (2018).

13. K. Basore, A. S. Kim, C. A. Nelson, R. Zhang, B. K. Smith, C. Uranga, L. Vang, M. Cheng, M. L. Gross, J. Smith, M. S. Diamond, D. H. Fremont, Cryo-EM Structure of Chikungunya Virus in Complex with the Mxra8 Receptor. Cell 177, 1725–1737.e16 (2019).

14. H. Song, Z. Zhao, Y. Chai, X. Jin, C. Li, F. Yuan, S. Liu, Z. Gao, H. Wang, J. Song, L. Vazquez, Y. Zhang, S. Tan, C. M. Morel, J. Yan, Y. Shi, J. Qi, F. Gao, G. F. Gao, Molecular Basis of Arthritogenic Alphavirus Receptor MXRA8 Binding to Chikungunya Virus Envelope Protein. Cell 177, 1714–1724.e12 (2019).

15. F. Feng, E. M. Bouma, G. Hu, Y. Zhu, Y. Yu, J. M. Smit, M. S. Diamond, R. Zhang, Colocalization of Chikungunya Virus with Its Receptor MXRA8 during Cell Attachment, Internalization, and Membrane Fusion. Journal of Virology 97, e01557–22 (2023).

16. R. Zhang, J. T. Earnest, A. S. Kim, E. S. Winkler, P. Desai, L. J. Adams, G. Hu, C. Bullock, B. Gold, S. Cherry, M. S. Diamond, Expression of the Mxra8 Receptor Promotes Alphavirus Infection and Pathogenesis in Mice and Drosophila. Cell Rep 28, 2647–2658.e5 (2019).

17. A. S. Kim, O. Zimmerman, J. M. Fox, C. A. Nelson, K. Basore, R. Zhang, L. Durnell, C. Desai, C. Bullock, S. L. Deem, J. Oppenheimer, B. Shapiro, T. Wang, S. Cherry, C. B. Coyne, S. A. Handley, M. J. Landis, D. H. Fremont, M. S. Diamond, An Evolutionary Insertion in the Mxra8 Receptor-Binding Site Confers Resistance to Alphavirus Infection and Pathogenesis. Cell Host & Microbe 27, 428–440.e9 (2020).

18. R. Groza, K. V. Schmidt, P. M. Müller, P. Ronchi, C. Schlack-Leigers, U. Neu, D. Puchkov, R. Dimova, C. Matthaeus, J. Taraska, T. R. Weikl, H. Ewers, Adhesion energy controls lipid binding-mediated endocytosis. Nat Commun 15, 2767 (2024).

19. H. Ewers, A. Helenius, >Lipid-Mediated Endocytosis. >Cold Spring Harb Perspect Biol 3, a004721 (2011).

20. A. P. Liu, F. Aguet, G. Danuser, S. L. Schmid, Local clustering of transferrin receptors promotes clathrin-coated pit initiation. Journal of Cell Biology 191, 1381–1393 (2010).

21. M. Frick, N. A. Bright, K. Riento, A. Bray, C. Merrified, B. J. Nichols, Coassembly of Flotillins Induces Formation of Membrane Microdomains, Membrane Curvature, and Vesicle Budding. Current Biology 17, 1151–1156 (2007).

22. O. O. Glebov, N. A. Bright, B. J. Nichols, Flotillin-1 defines a clathrin-independent endocytic pathway in mammalian cells. Nat Cell Biol 8, 46–54 (2006).

23. D. Planchon, E. Rios Morris, M. Genest, F. Comunale, S. Vacher, I. Bièche, E. V. Denisov, L. A. Tashireva, V. M. Perelmuter, S. Linder, P. Chavrier, S. Bodin, C. Gauthier-Rouvière, MT1-MMP targeting to endolysosomes is mediated by upregulation of flotillins. J Cell Sci 131, jcs218925 (2018).

24. M. Genest, F. Comunale, D. Planchon, P. Govindin, D. Noly, S. Vacher, I. Bièche, B. Robert, H. Malhotra, A. Schoenit, L. A. Tashireva, J. Casas, C. Gauthier-Rouvière, S. Bodin, Upregulated flotillins and sphingosine kinase 2 derail AXL vesicular traffic to promote epithelial-mesenchymal transition. J Cell Sci 135, jcs259178 (2022).

25. Z. Fu, R. MacKinnon, Structure of the flotillin complex in a native membrane environment. Proceedings of the National Academy of Sciences 121, e2409334121 (2024).

26. M.-A. Lu, Y. Qian, L. Ma, J. Hong, X. Li, L. Yu, Q. Guo, N. Gao, Molecular mechanisms of flotillin complexes in organizing membrane microdomains. Nat Commun 17, 2541 (2026).

27. G. P. Solis, M. Hoegg, C. Munderloh, Y. Schrock, E. Malaga-Trillo, E. Rivera-Milla, C. A. O. Stuermer, Reggie/flotillin proteins are organized into stable tetramers in membrane microdomains. Biochem J 403, 313–322 (2007).

28. F. Wernert, S. B. Moparthi, F. Pelletier, J. Lainé, E. Simons, G. Moulay, F. Rueda, N. Jullien, S. Benkhelifa-Ziyyat, M.-J. Papandréou, C. Leterrier, S. Vassilopoulos, The actin-spectrin submembrane scaffold restricts endocytosis along proximal axons. Science 385, eado2032 (2024).

29. K. A. Sochacki, A. M. Dickey, M.-P. Strub, J. W. Taraska, Endocytic proteins are partitioned at the edge of the clathrin lattice in mammalian cells. Nat Cell Biol 19, 352–361 (2017).

30. D. F. Martínez-Pulgarín, F. R. Chowdhury, W. E. Villamil-Gomez, A. J. Rodriguez-Morales, G. M. Blohm, A. E. Paniz-Mondolfi, Ophthalmologic aspects of chikungunya infection. Travel Medicine and Infectious Disease 14, 451–457 (2016).

31. A. S. Dixon, M. K. Schwinn, M. P. Hall, K. Zimmerman, P. Otto, T. H. Lubben, B. L. Butler, B. F. Binkowski, T. Machleidt, T. A. Kirkland, M. G. Wood, C. T. Eggers, L. P. Encell, K. V. Wood, NanoLuc Complementation Reporter Optimized for Accurate Measurement of Protein Interactions in Cells. ACS Chem Biol 11, 400–408 (2016).

32. W. Qiao, S. Wang, C. Zhang, Z. Huang, A split NanoLuc complementation-based human norovirus-like particle entry assay facilitates evaluation of anti-norovirus antibodies in live cells. Antiviral Research 197, 105231 (2022).

33. M. Sasaki, P. D. Anindita, W. Phongphaew, M. Carr, S. Kobayashi, Y. Orba, H. Sawa, Development of a rapid and quantitative method for the analysis of viral entry and release using a NanoLuc luciferase complementation assay. Virus Research 243, 69–74 (2018).

34. X. Zhang, E. Wojcikiewicz, V. T. Moy, Force Spectroscopy of the Leukocyte Function- Associated Antigen-1/Intercellular Adhesion Molecule-1 Interaction. Biophysical Journal 83, 2270–2279 (2002).

35. X. Zhang, V. T. Moy, Cooperative adhesion of ligand–receptor bonds. Biophysical Chemistry 104, 271–278 (2003).

36. M. Delguste, C. Zeippen, B. Machiels, J. Mast, L. Gillet, D. Alsteens, Multivalent binding of herpesvirus to living cells is tightly regulated during infection. Science Advances 4, eaat1273 (2018).

37. E. Bernard, R. Hamel, A. Neyret, P. Ekchariyawat, J.-P. Molès, G. Simmons, N. Chazal, P. Desprès, D. Missé, L. Briant, Human keratinocytes restrict chikungunya virus replication at a post-fusion step. Virology 476, 1–10 (2015).

38. L.-M. Jenster, K.-E. Lange, S. Normann, A. Vom Hemdt, J. D. Wuerth, L. D. J. Schiffelers, Y. M. Tesfamariam, F. N. Gohr, L. Klein, I. H. Kaltheuner, S. Ebner, D. J. Lapp, J. Mayer, J. Moecking, H. L. Ploegh, E. Latz, F. Meissner, M. Geyer, B. M. Kümmerer, F. I. Schmidt, P38 kinases mediate NLRP1 inflammasome activation after ribotoxic stress response and virus infection. Journal of Experimental Medicine 220, e20220837 (2023).

39. T. E. Hoornweg, M. K. S. van Duijl-Richter, N. V. A. Nuñez, I. C. Albulescu, M. J. van Hemert, J. M. Smit, Dynamics of Chikungunya Virus Cell Entry Unraveled by Single-Virus Tracking in Living Cells. Journal of Virology 90, 4745–4756 (2016).

40. O. Zimmerman, A. C. Holmes, N. M. Kafai, L. J. Adams, M. S. Diamond, Entry receptors — the gateway to alphavirus infection. J Clin Invest 133 (2023).

41. E. Guillaume, F. Comunale, N. Do Khoa, D. Planchon, S. Bodin, C. Gauthier-Rouvière, Flotillin micro-domains stabilize Cadherins at cell-cell junctions. Journal of Cell Science, jcs.133975 (2013).

42. S. Bodin, H. Elhabashy, E. Macdonald, D. Winter, C. Gauthier-Rouvière, Flotillins in membrane trafficking and physiopathology. Biology of the Cell 117, e2400134 (2025).

43. B. Gay, E. Bernard, M. Solignat, N. Chazal, C. Devaux, L. Briant, pH-dependent entry of chikungunya virus into Aedes albopictus cells. Infection, Genetics and Evolution 12, 1275–1281 (2012).

44. F. Schmidt, A. Thywißen, M. Goldmann, C. Cunha, Z. Cseresnyés, H. Schmidt, M. Rafiq, S. Galiani, M. H. Gräler, G. Chamilos, J. F. Lacerda, A. Campos, C. Eggeling, M. T. Figge, T. Heinekamp, S. G. Filler, A. Carvalho, A. A. Brakhage, Flotillin-Dependent Membrane Microdomains Are Required for Functional Phagolysosomes against Fungal Infections. Cell Reports 32, 108017 (2020).

45. K. Riento, Q. Zhang, J. Clark, F. Begum, E. Stephens, M. J. Wakelam, B. J. Nichols, Flotillin proteins recruit sphingosine to membranes and maintain cellular sphingosine-1- phosphate levels. PLoS ONE 13, e0197401 (2018).

46. H. Shen, F. Giordano, Y. Wu, J. Chan, C. Zhu, I. Milosevic, X. Wu, K. Yao, B. Chen, T. Baumgart, D. Sieburth, P. De Camilli, Coupling between endocytosis and sphingosine kinase 1 recruitment. Nat Cell Biol 16, 652–662 (2014).

47. J. Singh, H. Elhabashy, P. Muthukottiappan, M. Stepath, M. Eisenacher, O. Kohlbacher, V. Gieselmann, D. Winter, Cross-linking of the endolysosomal system reveals potential flotillin structures and cargo. Nat Commun 13, 6212 (2022).

48. M.-A. Lu, Y. Qian, L. Ma, J. Hong, X. Li, L. Yu, Q. Guo, N. Gao, Molecular mechanisms of flotillin complexes in organizing membrane microdomains. Nat Commun 17, 2541 (2026).

49. K. Basore, A. S. Kim, C. A. Nelson, R. Zhang, B. K. Smith, C. Uranga, L. Vang, M. Cheng, M. L. Gross, J. Smith, M. S. Diamond, D. H. Fremont, Cryo-EM Structure of Chikungunya Virus in Complex with the Mxra8 Receptor. Cell 177, 1725–1737.e16 (2019).

50. D. L. Vanlandingham, K. Tsetsarkin, C. Hong, K. Klingler, K. L. McElroy, M. J. Lehane, S. Higgs, Development and characterization of a double subgenomic chikungunya virus infectious clone to express heterologous genes in *Aedes aegypti* mosqutioes. Insect Biochemistry and Molecular Biology 35, 1162–1170 (2005).

51. C. Chuong, T. A. Bates, J. Weger-Lucarelli, Infectious cDNA clones of two strains of Mayaro virus for studies on viral pathogenesis and vaccine development. Virology 535, 227–231 (2019).

52. S.-E. Ong, M. Schenone, A. A. Margolin, X. Li, K. Do, M. K. Doud, D. R. Mani, L. Kuai, X. Wang, J. L. Wood, N. J. Tolliday, A. N. Koehler, L. A. Marcaurelle, T. R. Golub, R. J. Gould, S. L. Schreiber, S. A. Carr, Identifying the proteins to which small-molecule probes and drugs bind in cells. Proc. Natl. Acad. Sci. U.S.A. 106, 4617–4622 (2009).

53. J. Cox, M. Mann, MaxQuant enables high peptide identification rates, individualized p.p.b.-range mass accuracies and proteome-wide protein quantification. Nat Biotechnol 26, 1367–1372 (2008).

54. J. Cox, N. Neuhauser, A. Michalski, R. A. Scheltema, J. V. Olsen, M. Mann, Andromeda: A Peptide Search Engine Integrated into the MaxQuant Environment. J. Proteome Res. 10, 1794–1805 (2011).

55. S. Tyanova, T. Temu, P. Sinitcyn, A. Carlson, M. Y. Hein, T. Geiger, M. Mann, J. Cox, The Perseus computational platform for comprehensive analysis of (prote)omics data. Nat Methods 13, 731–740 (2016).

56. J. Heuser, The Production of ‘Cell Cortices’ for Light and Electron Microscopy. Traffic 1, 545–552 (2000).

57. F. Sumbul, N. Hassanpour, J. Rodriguez-Ramos, F. Rico, One-Step Calibration of AFM in Liquid. Front. Phys. 8 (2020).

58. S. Ivanchenko, W. J. Godinez, M. Lampe, H.-G. Kräusslich, R. Eils, K. Rohr, C. Bräuchle, B. Müller, D. C. Lamb, Dynamics of HIV-1 Assembly and Release. PLOS Pathogens 5, e1000652 (2009).

